# Autologous Reconstruction of the Human Endometrium from Menstrual Fluid Supports Blastoid Implantation

**DOI:** 10.64898/2026.12.25.776761

**Authors:** Jonna S van den Berg, Tomas E J C Noordzij, Jonelle Meijer, Katharina F. Sonnen, Debby Gawlitta, Willem M J A Verpoest, Gaby S Steba

**Affiliations:** Department of Reproductive Medicine and Gynaecology, Translational Reproductive Medicine Lab, University Medical Centre Utrecht (UMCU); Utrecht, the Netherlands; Hubrecht Institute, Royal Netherlands Academy of Arts and Sciences (KNAW) and University Medical Centre Utrecht (UMC); Utrecht, the Netherlands; Department of Oral and Maxillofacial Surgery, Prosthodontics and Special Dental Care, University Medical Center Utrecht, Utrecht, the Netherlands; Department of Orthopedics, University Medical Center Utrecht, Utrecht, the Netherlands

## Abstract

Successful embryo implantation depends on coordinated interactions between the embryo and a receptive endometrium. Although increasingly complex endometrium models have emerged, integrating physiologically relevant tissue architecture with autologous epithelial, stromal, and immune cells remains challenging. Here, we establish the Menstrual fluid-derived Autologous Tissue Construct of the Human endometrium (MATCH), a three-dimensional (3D) model integrating epithelial, stromal, and uterine natural killer (uNK) cells isolated from a single menstrual fluid (MF) collection. MATCH recreated key architectural features of the human endometrium, including polarized luminal epithelium, gland-like invaginations continuous with the luminal epithelium, and an underlying stromal compartment containing autologous uNK cells and embedded glandular epithelium. Sequential hormone stimulation with estradiol and progesterone induced epithelial differentiation and stromal decidualization-associated changes, recapitulating aspects of the transition from a proliferative to secretory phase. To assess implantation-associated functionality, human blastoids were transferred onto hormonally differentiated constructs. Blastoid attachment to MATCH was hormone-dependent, increasing from approximately 8.9% in proliferative-phase constructs to approximately 63.3% in secretory-phase constructs. Following attachment, blastoids exhibited outgrowth and invasion into the underlying stromal compartment. Furthermore, incorporation of endothelial colony-forming cells (ECFCs) enabled formation of self-organized endothelial capillary-like networks, demonstrating the capacity of MATCH to accommodate vascular organization. Together, these findings establish MATCH as a donor-matched endometrial model that combines physiologically relevant tissue architecture with the capacity to support blastoid attachment and invasion. By integrating these features using a non-invasively collected cell source, MATCH provides a platform for investigating embryo-endometrial interactions and offers opportunities to study donor-dependent variation in endometrial physiology.

## Introduction

Successful embryo implantation requires coordinated interactions between the developing embryo and the maternal endometrium. Despite advances in assisted reproduction, implantation remains a major limiting step for pregnancy success following *in vitro* fertilization (Smeenk *et al*., 2023; Bulletti *et al*., 2025). Endometrial receptivity is restricted to the mid-secretory phase of the menstrual cycle and requires spatiotemporal regulation of epithelial differentiation, stromal decidualization, vascular remodeling, and maternal immune adaptation to the semi-allogeneic embryo (Cha *et al*., 2012; Muter *et al*., 2023). Disruption of these processes may compromise implantation, yet understanding how they are coordinated remains challenging because the earliest stages of human implantation are largely inaccessible to direct investigation *in vivo*. This highlights the need for physiologically relevant *in vitro* models that reproduce key features of the maternal endometrium and enable investigation of embryo–endometrial interactions.

Advances in endometrial organoid technology have enabled long-term culture of hormone-responsive epithelial cells (Boretto *et al*., 2017; Turco *et al*., 2017), facilitating the development of increasingly complex three-dimensional (3D) endometrial models. These include epithelial-stromal assembloids, microfluidic organ-on-chip systems, and vascularized models. More recently, models incorporating embryonic components, such as blastoids, have enabled the study of embryo attachment and early implantation (Ahn *et al*., 2021; Park *et al*., 2022; Tian *et al*., 2023; Shibata *et al*., 2024; Lee *et al*., 2025; Li *et al*., 2026; Molè *et al*., 2026). However, integrating an embryo-accessible luminal epithelium with autologous stromal and immune populations remains an important challenge in endometrial modelling.

Obtaining primary endometrial tissue traditionally requires invasive biopsy procedures, which can restrict participant recruitment, repeated sampling across menstrual cycles, and broader implementation of patient-specific models. Menstrual fluid (MF) offers a non-invasive, readily accessible alternative containing epithelial, stromal, and immune cell populations of the endometrium (van der Molen *et al*., 2014; Schwalie *et al*., 2024). Previous studies have demonstrated the successful establishment of MF-derived epithelial organoids and stromal cultures, supporting their potential as a source of expandable hormone-responsive endometrial cells (Cindrova-Davies *et al*., 2021; Hewitt *et al*., 2023; Luongo *et al*., 2025). Importantly, MF-derived immune cells closely resemble the immune cell populations of endometrial biopsy counterparts and native endometrial environment (van der Molen *et al*., 2014). Among these are uterine natural killer (uNK) cells, the predominant immune population within the receptive endometrium (Wang *et al*., 2021), which are involved in maternal immune tolerance, trophoblast invasion, and vascular remodeling during early pregnancy (Moffett and Colucci, 2014; Wang *et al*., 2021; Wei *et al*., 2022). Because implantation involves immune recognition of a semi-allogeneic embryo, preserving immune compatibility between maternal epithelial, stromal, and immune populations is particularly relevant. MF therefore provides an opportunity to reconstruct a patient-derived autologous endometrial environment from a single non-invasive tissue collection.

Here, we establish the Menstrual fluid-derived Autologous Tissue Construct of the Human endometrium (MATCH), a 3D endometrial model assembled from epithelial, stromal, and uNK cells obtained from a single MF collection. MATCH reconstructs key features of human endometrial architecture, including a polarized luminal epithelium (LE), gland-like invaginations (GLS) continuous with the luminal surface, and an underlying stromal compartment containing embedded glandular epithelial (GE) structures and autologous uNK cells. MATCH is hormone responsive, recapitulates the transition from proliferative to secretory phase, and acquires a receptive state that supports blastoid attachment and invasion. Beyond its autologous core, MATCH can be extended with endothelial colony-forming cells (ECFCs) that self-organize into capillary-like networks. By integrating these features within a model derived from a single non-invasively collected sample, MATCH provides an autologous platform for investigating human endometrial physiology and early implantation-associated processes.

## Materials and Methods

### Ethics statement

The collection and use of menstrual fluid samples and endometrial biopsies were approved by the Institutional Review Board (17-592) and the Biobank Research Ethics Committee (17-784) of the University Medical Centre Utrecht (UMCU). The collection and use of human umbilical cord blood was approved by the Biobank Research Ethics Committee (01-230/K) of the UMCU. All participants provided written informed consent prior to inclusion.

The human embryonic stem cell line H9W1 was previously derived and distributed with informed consent that permitted research use including genetic modification and differentiation. No new stem cell lines were derived, and no fetal or embryonic tissue or donated blastocysts were used. Blastoids were cultured for a maximum of 9 days, and neither blastoids nor other human-derived cells or embryo models were transferred into the uterus of animals or humans. All work complied with Dutch legislation governing human embryonic stem cell research and the International Society for Stem Cell Research (ISSCR) Guidelines for Stem Cell Research and Clinical Translation (2021).

### Isolation and culture of menstrual fluid-derived endometrial cells

MF was collected from healthy donors (n = 2) of reproductive age with a regular menstrual cycle (21-35 days) and no known gynecological disorders. Use of contraceptives was an exclusion criterion, as contraceptive use alters MF cellular composition (Gurbanova *et al*., 2025). Donor demographics are detailed in **Supplementary Table S1.** Donors received standardized instructions for using a reusable menstrual cup (YONI, the Netherlands) and collected MF during the first 36 h of menstruation, as previous studies have demonstrated optimal recovery of endometrial cells during this period (van der Molen *et al*., 2014). Collected MF was transferred into a sterile 50 mL tube containing 10 mL of MF collection medium (**Supplementary Table S2**). Samples were stored at 4 °C until processing, and all samples were processed within 24 h.

MF was centrifuged at 600 x *g* for 5 min and washed several times with ice-cold PBS containing 1% Pen/Strep (10,000 U/mL; 15140122, Gibco, Waltham, MA, USA) (PBS/PS) until the supernatant was clear and colorless. The pellet was digested for 45 min at 37 °C on a roller mixer in 15 mL digestion medium (**Supplementary Table S3**). The digest was strained sequentially through 100 µm and 40 µm cell strainers (Greiner Bio-One, Alphen aan den Rijn, The Netherlands).

To establish endometrial epithelial organoids (EEOs), glandular fragments retained on the 100 µm and 40 µm cell strainers were backwashed with AdDMEM+++ (Advanced DMEM/F12 (12634010, Gibco) supplemented with 1% Pen/Strep (10,000 U/mL, Gibco), 1x HEPES (15630080, Gibco), and 1x GlutaMAX (35050061, Gibco)), pelleted at 400 x *g* for 5 min, and resuspended in 70% Basement Membrane Extract (BME; 3536-005-02, Cultrex^®^ Reduced Growth Factor BME, Type 2; R&D Systems, Minneapolis, MN, USA), in AdDMEM+++ with 10 µM Y-27632 (ab120129, Abcam, Cambridge, UK). Two 15 µL droplets were seeded per well of a pre-warmed 24-well plate and allowed to solidify for 20 min at 37 °C. Droplets were overlaid with 500 µL organoid expansion medium (ExM; **Supplementary Table S4**) containing 5 µM Y-27632 (Abcam). After 96 h, ExM was supplemented with 1 nM 17β-estradiol (E2; E2758, Sigma-Aldrich, St. Louis, MO, USA), and medium was refreshed three times a week. EEOs were passaged regularly every 7-14 days at a 1:3 or 1:4 ratio. For passaging, BME droplets were dissolved in ice-cold AdDMEM+++, after which EEOs were pelleted (200 x *g*, 5 min, 4 °C) and mechanically fragmented by repeated pipetting. Fragmented EEOs were reseeded in fresh BME as described above.

For isolation of uNK cells, the flow-through of the 40 µm strainer was enriched by magnetically activated cell sorting (MACS) using the CD56^+^CD16^-^ Isolation Kit (130-092-660, Miltenyi Biotec, Bergisch Gladbach, Germany), according to the manufacturer’s instructions. The CD56+CD16- eluted fraction was washed with PBS/PS and resuspended in RPMI 1640 (Gibco) supplemented with 10% CS-FBS, 1% Pen/Strep (10,000 U/mL, Gibco), 1x HEPES (Gibco), 1x GlutaMAX (Gibco), and 10 ng/mL interleukin-15 (IL-15; 200-15-10UG, Peprotech, Cranbury, NJ, USA). Cells were maintained in non-tissue culture treated 6-well plates at 37 °C with 5% CO_2_ up to 3 days before incorporation into MATCH. Alternatively, uNK cells were cryopreserved in Cell Recovery Medium 12648010, Gibco using a Mr. Frosty freezer container (Thermo Fisher Scientific, Waltham, MA, USA) at -80 °C and transferred for storage in liquid nitrogen until use. For MATCH assembly, cryopreserved cells were thawed 1-2 days before incorporation and cultured in uNK cell medium as described above.

For isolation of endometrial stromal cells (ESCs), the non-NK fraction of the MACS was washed with PBS/PS and plated in tissue-culture treated flasks in stromal expansion medium (**Supplementary Table S5**). ESCs were purified by differential attachment. After 24 h, non-adherent cells were removed by washing twice with PBS and refreshing the medium. Cells were expanded to 80-90% confluency, and passaged using 0.25% Trypsin-EDTA (25200072, Gibco).

Cell identity was confirmed by positive immunofluorescence staining of E-cadherin and PAX8 (for EEOs), CD56 (for uNK cells), and Vimentin and CD10 (ESCs), as depicted in **Figure 1**.

**Figure 1:**
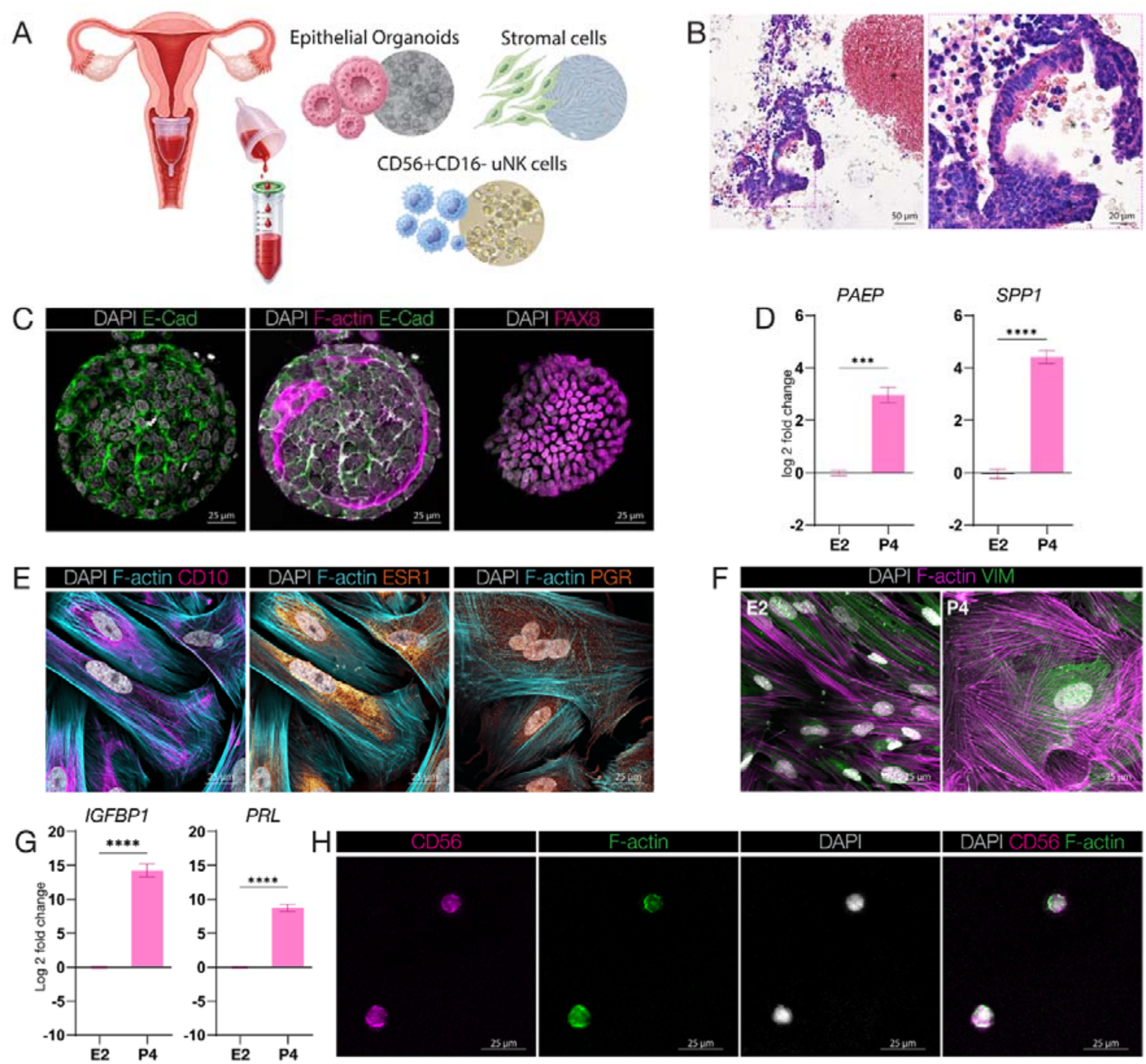
Characterization of endometrial epithelial, stromal, and uterine natural killer cells derived from menstrual fluid. **(A)** Schematic overview of the isolation of endometrial epithelial organoids (EEOs), stromal cells (ESCs), and uterine natural killer (uNK) cells from menstrual fluid (MF) using a menstrual cup. **(B)** Hematoxylin and eosin (H&E) staining of MF showing endometrial glandular fragments (cyan arrowhead), stromal cells (white asterisk), immune cells (red asterisk) and red blood cells (black asterisk). The pink boxed area is shown at higher magnification on the right. **(C)** Immunofluorescence (IF) staining of MF-derived EEOs for E-cadherin (green), F-actin (phalloidin; magenta), and nuclei (DAPI; grey). **(D)** Expression of progestogen-associated endometrial protein (PAEP) and osteopontin (SPP1) in EEOs cultured under proliferative (estradiol; E2) or secretory (E2 + progesterone (P4) + cyclic AMP (cAMP)) conditions. Data are presented as log_2_ fold change relative to E2 treated EEOs. **(E)** IF staining of MF-derived ESCs stained for F-actin (phalloidin; cyan), CD10 (magenta), and estrogen receptor (ESR; orange), and progesterone receptor (PR; orange). Nuclei were counterstained with DAPI (grey). **(F)** IF staining of MF-derived ESCs showing morphological changes associated with decidualization following treatment with cAMP and P4. F-actin (phalloidin; magenta), vimentin (VIM; green), and nuclei (DAPI; grey). **(G)** RT-qPCR analysis of the decidualization-associated genes insulin-like growth factor binding protein-1 (IGFBP1) and prolactin (PRL) in MF-derived ESCs cultured under proliferative (E2) or secretory (E2 + P4 + cAMP) conditions. Data are presented as log_2_ fold change relative to E2-treated ESCs. **(H)** IF staining of MF-derived uNK cells for CD56 (magenta), F-actin (phalloidin; green), and nuclei (DAPI; grey). Bars represent the mean ± SEM. Statistical significance was determined using Welch’s t-test *** P ≤ 0.001, **** P ≤ 0.0001.

### Endometrial biopsy and cell isolation

Endometrial biopsies were obtained from healthy donors (n = 3), as previously described (Bui *et al*., 2020; van den Berg *et al*., 2025). Donor demographics are detailed in **Supplementary Table S1.** In short, biopsies were obtained with an endometrial biopsy catheter (Pipelle de Cornier, CCD International, Paris, France) and collected in Advanced DMEM/F-12 (Gibco) supplemented with 5% FBS (Biowest, Nuaillé, France) and 2% Pen/Strep (10,000 U/mL, Gibco). Tissue was washed with PBS, cut into small pieces, resuspended in cryopreservation medium (12648010, Gibco), frozen slowly at -80 °C in a Mr. Frosty freezing container (Thermo Fisher Scientific) and stored in liquid nitrogen (–196 °C) until cell isolation.

EEOs and ESCs were isolated from frozen biopsies. Tissue was rapidly thawed at 37 °C, diluted in Advanced DMEM/F-12 (Gibco) with 10% FBS (Biowest), and centrifuged (200 x *g,* 5 min). The tissue was minced and digested for 2 h at 37 °C in 10 mL digestion medium (**Supplementary Table S3**) with regular mechanical disruption by pipetting to facilitate dissociation of the intact endometrial tissue architecture. Digestion was stopped with Advanced DMEM/F-12 containing 10% FBS, and the suspension was passed through a 40 µm cell strainer. EEOs were established from the glandular fragments retained on the strainer and cultured as described for MF-derived EEOs. For ESCs, the flow through was plated directly in tissue culture treated flasks and purified by differential attachment as described for MF, without the uNK cell isolation step.

### Endothelial colony-forming cells isolation and culture

ECFCs were isolated from a human umbilical cord blood donor (n = 1) after caesarean section and cultured according to previously established protocols (Klotz *et al*., 2019). Briefly, cord blood was diluted with PBS/2 mM EDTA (1:1) and the mononuclear cells were isolated by Ficoll-Paque (1.077 g/mL, GE17-1440-02, GE Healthcare, Hoevelaken, the Netherlands) density gradient centrifugation (400 x *g*). 2 x 10^7^ mononuclear cells were plated in a 50 µg/mL collagen type I-coated (Rat tail; 354249, Corning, New York, NY, USA) well of a six-well plate with 1 mL complete endothelial growth medium-2 (EGM-2) consisting of Endothelial Basal Medium-2 (CC-3156, Lonza, Basel, Switzerland), supplemented with SingleQuots (CC-4176, Lonza), 1% Pen/Strep (Gibco), and 10% heat-inactivated FBS (Biowest). Medium was changed daily for the first 7 days and three times weekly thereafter. ECFC colony outgrowth was observed between weeks 2 and 4. For routine cell culture, ECFCs were passaged before reaching confluency using 0.25% trypsin-EDTA (Gibco) and replated at approximately 7,000 cells/cm^2^ on 0.1% gelatin-coated culture flasks. Complete EGM-2 medium was used for cell expansion. ECFCs were expanded or cryopreserved for subsequent experiments.

### Generation of GFP-expressing ECFCs

ECFCs were seeded at a density of 4,700 cells/cm^2^ and transduced with a lentiviral pHAGE-2 vector encoding GFP under the control of the human EF-1α promoter, as described previously (Klotz *et al*., 2018). After 24 h, fresh EGM-2 was added to the cells. Selection of successfully transduced ECFCs occurred through addition of 3 µg/mL puromycin (P8833, Sigma-Aldrich) for a period of 10 days. Following antibiotic selection, GFP-positive ECFCs were expanded for two additional passages before use in experiments. GFP-ECFCs were subsequently used for endothelial network formation experiments.

### Fabrication of customized 3D-printed insert rings

Insert rings (outer diameter 6.5 mm, inner diameter 6.0 mm, thickness 0.25 mm, height 1.4 mm) for 24-well Transwell inserts (3470, Corning Inc.) were designed in Autodesk Fusion (Autodesk, Inc., San Francisco, CA, USA) and exported as STL files (print files provided **in Supplementary File**). Rings were printed using BioMed Clear v1 resin (FLBMCL01, Formlabs, Somerville, MA, USA), a biocompatible resin suitable for cell culture applications, with a Form 3B+ printer (Formlabs) at a layer thickness of 0.025 mm. Printed rings were washed for 15 min in tripropylene glycol methyl ether (TPM; 25498-49-1, 3D-Basics, Vienna, Austria) using a Form Wash (Formlabs), followed by three washes in fresh >99.9% isopropyl alcohol (IPA; 824, MG Chemicals, Ontario, Canada) with sonication (5 min each). Parts were dried using compressed air and UV-cured (Form Cure, Formlabs) for 10 min at 60 °C. Following UV curing, rings were autoclaved and stored at room temperature (RT) until use.

### Assembly of MATCH

Fabricated insert rings were positioned directly on the membrane surface of 24-well polyethylene terephthalate (PET) membrane Transwell^®^ inserts (3470; pore size 0.4 µm, growth area 0.33 cm^2^; Corning). Insert rings and inserts were coated with 45 µL of 0.05% (w/v) dopamine hydrochloride (PDA; H8502, Sigma-Aldrich) in a Tris-HCl buffer (10 mM, pH 8.5) for 1 h at 37 °C, after which the inserts were washed three times with PBS, and dried at 37 °C until use.

To assemble MATCH, donor-matched ESCs, EEOs, and uNK cells were combined in a Transwell-based culture system. ESCs (2x10^7^ cells/mL), uNK cells (2.5x10^6^ cells/mL), and EEOs (incorporated at a split ratio of 1:3 or 1:4, depending on donor-specific growth rates) were resuspended in ice-cold hydrogel consisting of equal volumes of Collagen I (5 mg/mL; 5074, PureCol^®^ EZ Gel, Type I bovine collagen, Advanced Biomatrix, Carlsbad, CA, USA), Matrigel (CLS356231, Matrigel^®^ GFR Basement Membrane Matrix, Sigma-Aldrich), and AdDMEM+++, supplemented with 10 µM Y-27632 (Abcam). 40 µL of the cell-laden hydrogel suspension was seeded into the apical compartment of the Transwell insert and solidified for 45 min at 37 °C. Subsequently, approximately 4x10^4^ donor-matched EEO-derived single cells were gently deposited on top of the solidified hydrogel in ExM supplemented with 10 µM Y-27630 (Abcam), to create the luminal epithelial layer. 400 µL of ExM supplemented with 10 µM Y-27630 (Abcam) was added in the basolateral part of the Transwell insert. After 24 h, ExM was supplemented with 10 µM Y-27630 (Abcam) and 10 nM E2 (Sigma-Aldrich), and basolateral medium was refreshed every 2 days. On day 5, apical medium was removed to establish an air-liquid interface (Tian *et al*., 2023). Simultaneously, constructs were differentiated towards either a proliferative-phase phenotype by maintaining 10 nM E2 (Sigma-Aldrich), or a secretory phenotype using 10 nM E2 (Sigma-Aldrich), 1 µM progesterone (P4; P8783, Sigma-Aldrich), and 0.5 mM 8-Bromoadenosine 3’,5’-cyclic monophosphate (cAMP; B5386, Merck, Darmstadt, Germany). Differentiation was maintained until days 8 and 12, respectively, to allow sufficient time for acquisition of the secretory phenotype.

For vascularized MATCH constructs, GFP-ECFCs were incorporated into the hydrogel matrix at a density of 1 x 10^7^ cells/mL, together with ESCs, EEOs, and uNK cells at the same density as described above. To support endothelial cell survival and vascular network formation within MATCH, ExM was supplemented with 50 ng/mL basic fibroblast growth factor (bFGF; 234-FSE-025, R&D Systems, Inc.) and 20 ng/mL vascular endothelial growth factor (VEGF; 130-109-383, Miltenyi Biotec). All other culture conditions and hormonal differentiation protocols were maintained as described above.

### Human embryonic stem cell culture

Human naïve embryonic stem cells (H9W1 line) were maintained in PXGL medium (**Supplementary Table S6**). Embryonic stem cells were cultured on irradiated mouse embryonic fibroblasts (MEFs) overlaid with a 10 mg/mL Geltrex (A1413202, Gibco) coating. Cultures were maintained at 37 °C, 5% CO_2_ and 5% O_2_ and passaged every 3-4 days as single cells using Accutase (07922, StemCell Technologies, Vancouver, Canada).

### Generation of fluorescent embryonic stem cell reporter lines

Human embryonic stem cell reporter lines expressing H2B-mNeonGreen (nuclear) or LifeAct-GFP (actin) and H2B-iRFP (nuclear) were generated by transposon-mediated integration as previously described (Noordzij *et al*., 2025). Briefly, embryonic stem cells were co-electroporated (NEPA21; Nepa Gene, Chiba, Japan) with an mT2TP transposase plasmid and the respective reporter plasmids and cultured in PXGL medium with 10 µM Y-27632 on MEFs and Geltrex. Polyclonal lines were established by antibiotic selection using 2 µg/mL puromycin (ant-pr-1, InvivoGen, Toulouse, France) and 100 µg/mL blasticidin (ant-bl-05, InvivoGen), followed by fluorescence-activated cell sorting (FACS) for reporter-positive cells. Reporter lines were periodically re-sorted by FACS to remove cells that had silenced reporter expression.

### Blastoid generation

Human embryonic stem cells and underlying MEFs were dissociated with Accutase (StemCell Technologies) for 5 min at 37 °C and dissociated into single cells by mechanical disruption. To deplete MEFs, dissociated cells were incubated on gelatin-coated wells for 60 min in PXGL medium. The supernatant containing unattached embryonic stem cells was collected, centrifuged (400 x *g* 4 min), and resuspended in N2B27 basal medium (**Supplementary table S6**) supplemented with 10 µM Y-27632 (StemCell Technologies). 5.4 x 10^4^ embryonic stem cells were seeded per well in an AggreWell microwell plate (34415, StemCell Technologies) in 500 µL N2B27 basal medium with 10 µM Y-27632 (StemCell Technologies) and incubated at 5% O_2_ at 37 °C. After 24 h, medium was replaced with 2 mL PALLY medium (**Supplementary table S6**). 48 h later, the medium was replaced with N2B27 medium containing 5 µM 1-oleoyl lysophosphatidic acid sodium salt (LPA; 3854, Tocris, Bristol, UK). Another 48 h later, blastoids were formed. Genetically engineered hESCs expressing LifeAct-GFP, H2B-iRFP, and H2B-mNeonGreen did not alter blastoid development and morphology (Noordzij *et al*., 2025).

### Blastoid culture in MATCH

For the culture of blastoids in MATCH, blastoids displaying uniform morphology, an apparent inner cell mass (ICM) compartment, and a diameter between 150 and 200 µm were selected using a stereomicroscope. For co-culture with proliferative-phase MATCH constructs, blastoids were maintained in mIVC1 medium, whereas for co-culture with secretory-phase MATCH constructs, mIVC1 was supplemented with 1 µM P4 (Sigma-Aldrich) (**Supplementary Table S7**). 8-10 blastoids were transferred to each MATCH construct in 100 µL culture medium and maintained at 37 °C, 5% CO_2_ and 20% O_2_. After 48 h, blastoid attachment was assessed by gentle washing to remove unattached blastoids. Blastoids that remained associated with the epithelial surface were classified as attached. Fresh mIVC1 medium, with or without 1 µM P4 (Sigma-Aldrich) depending on the experimental condition, was then added. After a further 24 h, medium was replaced with mIVC2 medium, supplemented with 1 µM P4 (Sigma-Aldrich) where appropriate (**Supplementary Table S7**). Co-cultures were maintained for a total of 3 days, after which samples were fixed for 1 h in 4% paraformaldehyde (PFA; J19943.K2, Thermo Fisher Scientific).

### Hormonal responsiveness of MF-derived endometrial cells

To assess the decidualization capacity of MF-derived (n = 2) and biopsy-derived (n = 3) ESCs, ESCs were cultured in stromal expansion medium (ESC-ExM; **Supplementary Table S5**) until approximately 80% confluency. Cells were subsequently cultured in either proliferative phase medium containing 10 nM E2 (ESC-E2; **Supplementary Table S5**), or in decidualization medium containing 10 nM E2, 1 µM P4, and 0.5 mM cAMP (ESC-decidualization; **Supplementary Table S5**). Medium was refreshed every other day for 7 days. Following treatment, cells were either lysed for RNA isolation or fixed for whole-mount immunofluorescence staining.

To assess the hormone responsiveness of MF-derived (n = 2) and biopsy-derived (n = 3) EEOs, EEOs were cultured in organoid expansion medium (ExM**; Supplementary Table S4**) for 2 days, followed by a 4-day culture in ExM supplemented with 10 nM E2. Thereafter, EEOs were maintained for an additional 5 days in either proliferative-phase conditions (10 nM E2), or secretory-phase conditions consisting of ExM supplemented with 10 nM E2, 1 µM P4, and 0.5 mM cAMP. Medium was refreshed every other day. Following treatment, organoids were either lysed for RNA isolation using lysis buffer (PureLink RNA Mini Kit; 13355364, Invitrogen, Thermo Fisher Scientific) or fixed for 30 min in 4% PFA (Thermo Fisher Scientific) for whole-mount immunofluorescence staining.

### Gene expression analysis

RNA was isolated using the PureLink RNA Mini Kit (13355364, Invitrogen, Thermo Fisher Scientific) combined with on-column DNase treatment using the PureLink DNase set (10207483, Invitrogen), according to the manufacturer’s instructions. One microgram of RNA was reverse transcribed into complementary DNA (cDNA) using the iScript Reverse Transcription Supermix (1708891, Bio-Rad Laboratories, Inc., Hercules, CA, USA) on a T100 Thermal Cycler (Bio-Rad). qRT-PCR was performed with 20 ng cDNA per reaction using iQ SYBR^®^ Green Supermix (1708886, Bio-Rad) and 500 nM forward and reverse primers (primer sequences are listed in **Supplementary Table S8**). Amplification and detection were conducted on a CFX96 Touch Real-Time PCR Detection System (Bio-Rad). Relative gene expression levels were calculated using the 2^-ΔΔCt^ method and normalized against the mean of three housekeeping genes (**Supplementary Table S8**). Log_2_ fold changes were determined by normalizing expression levels to E2-treated samples (control) and calculating the relative change for P4-treated samples.

### Whole-mount immunofluorescence

Cells and organoids were fixed with 4% PFA (Thermo Fisher Scientific) for 20 min at RT, whereas MATCH constructs were fixed for 1 h. Samples were washed three times with PBS and blocked and permeabilized for 1 h at RT in 5% bovine serum albumin (BSA; A7030, Sigma-Aldrich) prepared in PBS containing 0.3% Triton X-100 (PBST; X100, Sigma-Aldrich). Samples were subsequently incubated overnight at 4 °C with primary antibodies (**Supplementary Table S9**) in 5% BSA in 0.3% PBST. The samples were washed in 0.3% PBST (3 x 15 min) and incubated for 1 h at RT with secondary antibodies (**Supplementary Table S9**) and 2 µg/mL DAPI (D9542, Sigma-Aldrich), diluted in 5% BSA in 0.3% PBST. Whole-mount images were acquired using a Leica TCS SP8 confocal microscope (Leica Microsystems, Wetzlar, Germany).

### Histology and immunostaining

MATCH constructs were fixed for 1 h in 4% PFA (Thermo Fisher Scientific), dehydrated through a graded ethanol series (30%, 50%, 70%, 96%, and 100%), cleared in xylene, embedded in paraffin, and sectioned at 5 µm (**supplementary materials and methods** for detailed procedure). Prior to staining, sections were deparaffinized and rehydrated according to standard procedures.

For hematoxylin and eosin (H&E) staining, sections were stained with hematoxylin and eosin. For mucin detection, sections were incubated with 1% alcian blue (pH 2.5) for 30 min, followed by hematoxylin counterstaining. After H&E or alcian blue, sections were dehydrated and mounted using DPX mounting medium.

For PAEP immunohistochemistry, sections were incubated in 0.3% H_2_O_2_ for 15 min to block endogenous peroxidase activity. Antigen retrieval was performed in Tris-EDTA buffer (10 mM Tris, 1 mM EDTA, 0.05% Tween-20, pH 9.0) for 10 min at 95 °C. Sections were blocked for 1 h at RT in 5% BSA prepared in 0.1% PBST and incubated overnight at 4 °C with rabbit anti-PAEP antibody (0.1 µg/mL; HPA029473, Atlas Antibodies, Stockholm, Sweden). Following washing, sections were incubated with HRP-conjugated anti-rabbit antibody (DPVO55HRP, Immunologic, Arnhem, The Netherlands) for 30 min. Immunoreactivity was visualized using 3,3’-diaminobenzidine (DAB; SK-4100, Vector, Stuttgart, Germany) and counterstained with hematoxylin. Concentration-matched rabbit IgG (X0903, Dako, Glostrup, Denmark) was used as an isotype control.

For immunofluorescence staining, sections were subjected to antigen retrieval in Tris-EDTA buffer, blocked for 1 h at RT with 5% BSA prepared in 0.1% PBST and incubated overnight at 4 °C with primary antibodies (**Supplementary Table S9**). Following washing in PBST (3 x 5 min), sections were incubated for 1 h at RT with secondary antibodies (**Supplementary Table S9**) and counterstained with 2 µg/mL DAPI (Sigma-Aldrich) for 15 min at RT before mounting with Fluorsave (345789, Invitrogen).

### Image acquisition and quantitative analysis

Brightfield images of organoids and MATCH constructs were acquired using an EVOS imaging system (Thermo Fisher Scientific). Whole-mount immunofluorescence and immunofluorescent paraffin sections were imaged using a Leica TCS SP8-X confocal microscope (Leica Microsystems, Wetzlar, Germany). Histological sections, including H&E, alcian blue, and PAEP immunohistochemistry, were imaged using an Olympus BX51 microscope (Olympus, Tokyo, Japan). Endothelial network formation of vascularized MATCH constructs was imaged using a Leica Thunder microscope (Leica Microsystems).

Morphological analyses were performed using Fiji/ImageJ (National Institutes of Health, Bethesda, MD, USA). Luminal epithelial height, MATCH construct height, gland-like structure (GLS) depth and area, blastoid area, and blastoid invasion depth were quantified from brightfield and confocal images. Glandular epithelium structures within the MATCH matrix were quantified using Segment Anything Model for ImageJ (SAMJ) plugin (García-López-de-Haro *et al*., 2026) implemented in Fiji/ImageJ.

Vascular networks formed by ECFCs were quantified from maximum-intensity projections using AngioTool (v0.6a) (Zudaire *et al*., 2011). Vessel area, average vessel length, total vessel length, total branch points, total endpoints and lacunarity were recorded.

### Statistical analysis

Statistical analyses were performed using GraphPad Prism (version 11.1.0, GraphPad Software, Boston, MA, USA). Data are presented as mean ± standard deviation (SD) or standard error of the mean (SEM), as indicated in figure legends. Comparisons between two independent groups were performed using two-tailed unpaired Student’s *t*-test or Welch’s *t*-test, as appropriate. Comparisons among multiple groups were performed using one-way analysis of variance (ANOVA) followed by Tukey’s multiple-comparisons test. Two-way ANOVA followed by Tukey’s multiple-comparisons test was used to assess the effects of two independent factors. The statistical tests used are specified in the corresponding figure legends. Statistical significance was defined as *P* < 0.05.

## Results

### Menstrual fluid-derived endometrial cells retain lineage-specific phenotypes and hormone responsiveness

To address the limited availability of endometrial tissue, MF was used as a source of epithelial, stromal, and uNK cells (**Figure 1A**). H&E staining of MF revealed endometrial glandular fragments, stromal cells, immune cells and erythrocytes (**Figure 1B; Supplementary Figure S1A**), confirming the presence of multiple endometrial cell populations. Epithelial, stromal, and uNK cells were successfully isolated from each individual MF sample (8/8 samples from two donors), demonstrating consistent recovery of all three cell populations across repeated collections.

MF-derived epithelial cells were successfully expanded as EEOs, which exhibited positive staining for E-cadherin and PAX8, consistent with their epithelial and endometrial identity, respectively (**Figure 1C**). Upon secretory-phase stimulation with estradiol (E2), progesterone (P4), and cAMP, MF-derived EEOs significantly upregulated the expression of mid-secretory endometrial phase markers *PAEP* and *SPP1* compared with E2-treated controls (**Figure 1D**). While no morphological differences between MF and biopsy-derived EEOs were observed, secretory-phase stimulation of *PAEP* and *SPP1* expression was slightly but significantly greater in biopsy-derived EEOs (**Supplementary Figure S1B, C**).

MF-derived ESCs displayed a characteristic elongated fibroblast-like morphology and expressed CD10, vimentin (VIM), progesterone receptor (PR), and estrogen receptor 1 (ESR1) (**Figure 1E, F**). Exposure to decidualization medium induced the expected morphological transition toward enlarged cuboidal cells (**Figure 1F; Supplementary Figure S1D**), together with significant upregulation of decidualization-associated genes *IGFBP1*, *PRL*, *IL-15*, and *VEGF,* and downregulation of *Ki67* and *DIO2* (**Figure 1G; Supplementary Figure S1E**). Decidualization responses between MF and biopsy derived ESCs were comparable (**Supplementary Figure S1F**).

MF-derived uNK cells expressed the canonical uNK marker CD56 (**Figure 1H; Supplementary Figure S1G**). Furthermore, uNK cells were successfully recovered from all MF donors.

Collectively, these findings demonstrate that MF-derived epithelial, stromal, and immune cell populations retain lineage-specific characteristics and hormone responsiveness, supporting their use for reconstruction of multicellular endometrial models.

### MATCH recreates endometrial polarity, cytoarchitecture, and gland-like morphogenesis

To reconstruct the human endometrium from MF-derived cells, autologous ESCs, uNK cells, and EEOs were assembled within a Transwell-based hydrogel system (**Figure 2A**). Fragmented EEOs, ESCs, and uNK cells were embedded within the hydrogel to establish glandular and stromal compartments. Following hydrogel solidification, EEO-derived single cells were seeded onto the hydrogel surface to establish the luminal epithelium (LE) (**Figure 2A**). To obtain a flat hydrogel surface and provide mechanical anchoring, a custom PDA-coated, 3D-printed insert ring was incorporated into the Transwell system (**Figure 2A**). The ring, combined with a precisely defined hydrogel volume, prevented contact between the hydrogel and surrounding Transwell walls, thereby minimizing capillary-driven meniscus formation caused by surface tension and adhesion to the Transwell walls.

**Figure 2:**
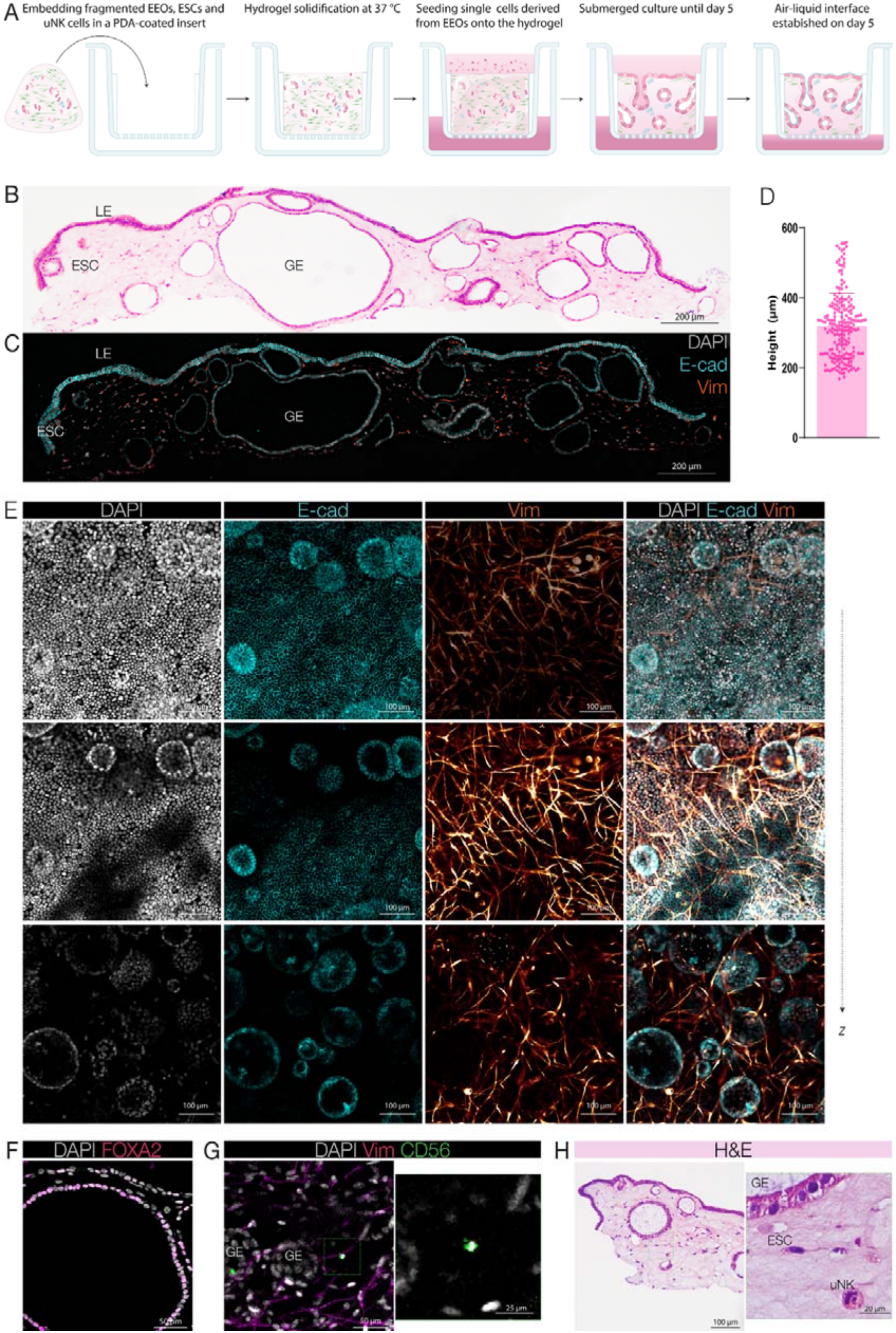
Morphology and cellular composition of the MATCH endometrium model. **(A)** Schematic overview of the menstrual fluid-derived autologous tissue construct of the human endometrium (MATCH) established in a Transwell system. A custom polydopamine (PDA)-coated 3D-printed insert ring was positioned on the membrane surface to maintain a flat hydrogel interface. Menstrual fluid (MF)-derived endometrial epithelial organoids (EEOs), representing glandular epithelium (GE), endometrial stromal cells (ESCs), and uterine natural killer (uNK) cells were embedded in a Matrigel–collagen I hydrogel. Subsequently, EEO-derived single epithelial cells were seeded onto the hydrogel surface to establish a luminal epithelium (LE). Created in BioRender. **(B)** Hematoxylin and eosin (H&E) stained cross-section of MATCH cultured under proliferative-phase conditions, showing the LE, GE, and stromal compartment. **(C)** Immunofluorescence (IF) staining of a MATCH cross-section cultured under proliferative-phase conditions. Epithelial structures were identified by E-cadherin (cyan), ESCs by vimentin (VIM; orange), and nuclei were counterstained with DAPI (grey). (**D**) Quantification of MATCH construct thickness from histological cross sections. Individual measurements are shown with mean ± SD. **(E)** IF staining of three representative z-planes of MATCH. The LE displays a polygonal organization of E-cadherin-postive cells (cyan). Beneath the LE, the stromal compartment contains VIM-posiive ESCs (orange) and embedded E-cadherin-positive GE structures (cyan). Nuclei were counterstained with DAPI (grey). (**F**) IF staining of a MATCH cross-section showing FOXA2-positive nuclei (magenta) within GE structures. Nuclei were counterstained with DAPI (grey). **(G)** IF staining showing CD56-positive uNK cells (green) distributed through the VIM-positive ESC compartment (magenta) following 8 days of culture under proliferative-phase conditions. Nuclei were counterstained with DAPI (grey). **(H)** H&E stained cross-section of MATCH demonstrating the localization of uNK cells within stromal compartment.

Histological and immunofluorescence analysis confirmed the establishment of a multicellular construct comprising a distinct LE compartment and an ESC compartment containing uNK cells and glandular epithelium (GE) (**Figure 2B, C**). The construct had a mean thickness of 319 ± 93 µm (mean ± SD), ranging from 168 to 558 µm (**Figure 2D**). A continuous LE layer covered the ESC compartment, displaying the characteristic polygonal, cobblestone-like morphology of epithelial cells (**Figure 2B, C, E).** Within the hydrogel, vimentin-positive ESCs formed an interconnected stromal network surrounding E-cadherin-positive GE structures with closed lumens (**Figure 2B, C, E; Supplementary Figure S2A, B**). These embedded structures expressed the gland-associated marker FOXA2, whereas the overlying LE was FOXA2-negative, supporting the identification of distinct LE and GE compartments (**Figure 2F**). CD56-positive uNK cells remained distributed throughout the stromal compartment during culture, with no detectable release or migration into the surrounding culture medium, suggesting their confinement within the hydrogel matrix (**Figure 2G, H; Supplementary Figure S2C**).

In addition to the embedded GE structures, the LE spontaneously generated gland-like structures (GLS) extending into the underlying stromal compartment (**Figure 3A**). Unlike the enclosed lumens of embedded GE structures, these epithelial invaginations remained continuous with the LE, with their lumens opening towards the luminal surface at the apical compartment. GLS formation was consistently observed throughout the model, although their morphology varied considerably. Individual structures extended from 24 µm to 129 µm into the stromal compartment, with a median depth of 61.0 µm. GLS exhibited a median area of 1,628 µm^2^ (IQR 870-4,148 µm^2^; range 162-25,000 µm^2^) (**Figure 3B, C**).

**Figure 3:**
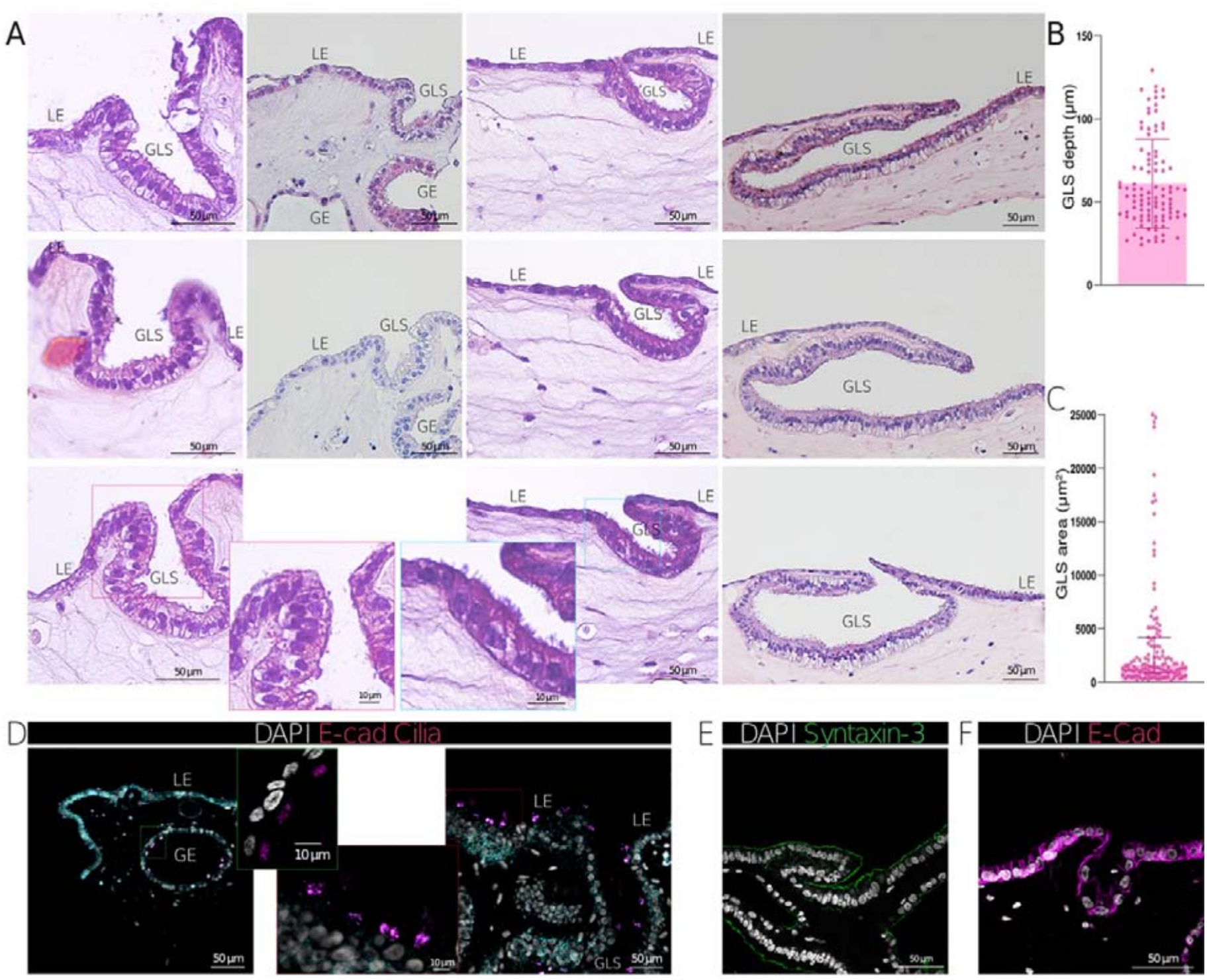
MATCH forms glandular-like structures that remain continuous with the luminal epithelium. **(A)** Representative consecutive hematoxylin and eosin (H&E)-stained sections showing glandular-like structures (GLS) in MATCH. GLS arise through invagination of the luminal epithelium (LE) into the stromal compartment while maintaining continuity with the LE surface and an open lumen. In contrast, glandular epithelial (GE) structures are fully embedded within the endometrial stromal cell (ESC) compartment. **(B)** Quantification of GLS invagination depth (µm) into the stromal compartment. Data are presented as median with IQR. **(C)** Quantification of GLS area (µm^2^), demonstrating heterogeneity in GLS size. Data are presented as median with IQR. **(D)** Immunofluorescence (IF) staining for acetylated α-tubulin (cilia; magenta) at the apical surface of LE, GE, and GLS. Epithelial cells were identified by E-cadherin (cyan) and nuclei were counterstained with DAPI (grey). **(E)** IF staining for the apical membrane marker syntaxin-3 (green), showing apical localization in LE, GE, and GLS. Nuclei were counterstained with DAPI (grey). **(F)** IF staining of a GLS for E-cadherin (magenta), illustrating epithelial continuity between the LE and GLS. Nuclei were counterstained with DAPI (grey).

Furthermore, acetylated α-tubulin-positive cilia were detected on the apical membrane of the LE, GE, and GLS structures (**Figure 3D**). Consistent with natural epithelial organization, the apical marker syntaxin-3 localized to the luminal surface of the LE, GE, and GLS (**Figure 3E**), demonstrating that apicobasal polarity was maintained following epithelial invagination.

Taken together, MATCH reconstructs a multicellular endometrial architecture comprising a continuous polarized LE, a stromal compartment containing ESCs and uNK cells, embedded GE structures, and GLS invaginations that remain continuous with the luminal surface.

### MATCH acquires a secretory and receptive endometrial phenotype when subjected to hormonal treatment

Sequential hormonal stimulation with estradiol and progesterone induced coordinated epithelial and stromal differentiation in MATCH, resulting in morphological and molecular characteristics of the secretory phase endometrium (**Figure 4A**). Alcian blue-positive signal was detected along the LE surface under both proliferative and secretory phase conditions, consistent with the presence of a mucosal barrier (**Figure 4B**). Yet only secretory-phase treated MATCH constructs showed mucus-positive staining within the GE, and induced supranuclear vacuoles, both characteristic features of endometrial glands in the secretory phase (**Figure 4B**). Consistent with this, PAEP protein was detected in the GE of secretory phase models but was absent under proliferative conditions (**Figure 4C; Supplementary Figure S3A**).

**Figure 4:**
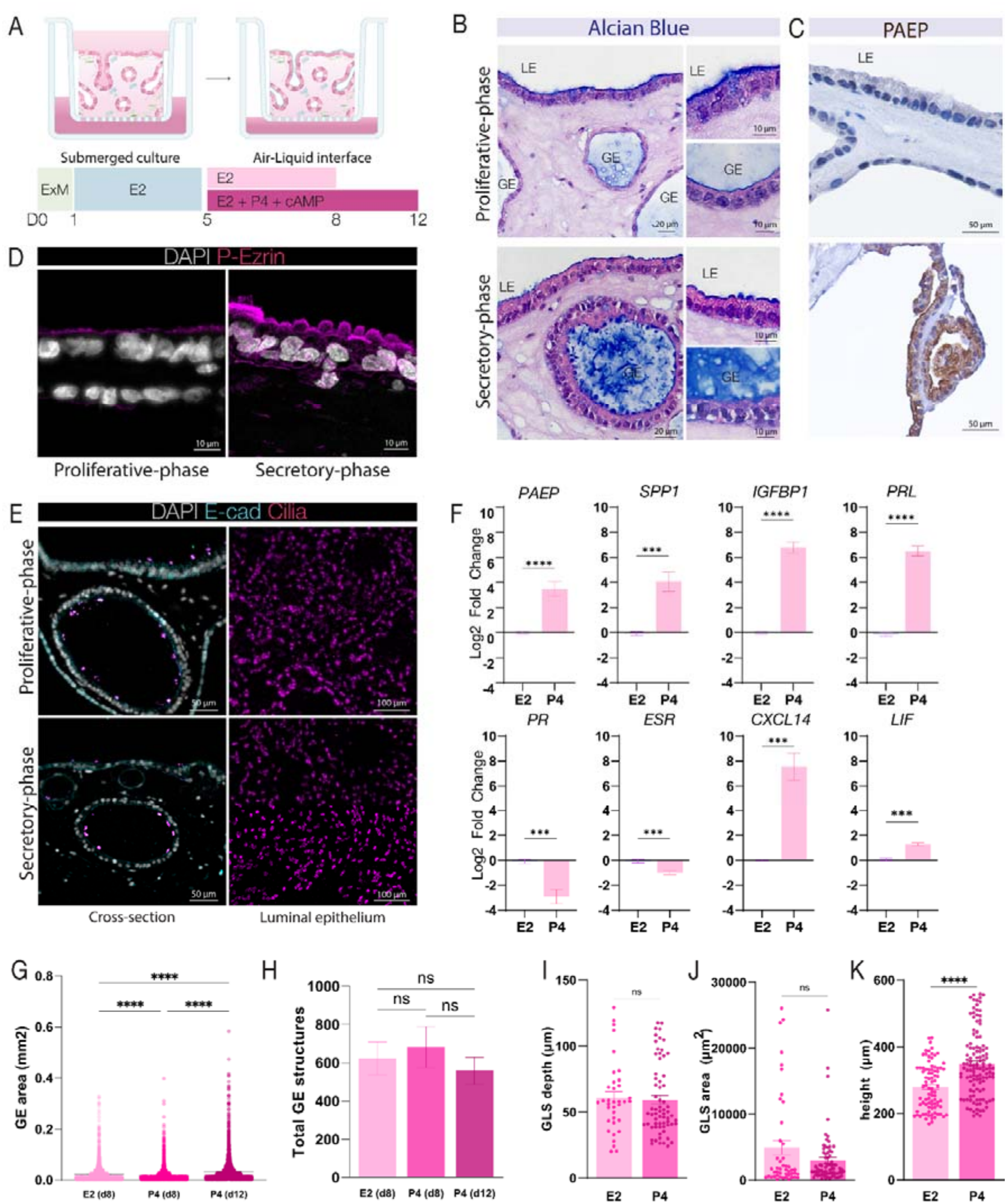
MATCH undergoes a proliferative-to-secretory transition following hormonal stimulation. **(A)** Experimental timeline used to establish proliferative-phase and secretory-phase MATCH constructs. Proliferative-phase conditions consisted of estradiol (E2), whereas secretory-phase conditions included E2, progesterone (P4), and cyclic AMP (cAMP). Created in BioRender. **(B)** Representative Alcian Blue-stained sections of proliferative- and secretory-phase MATCH. Secretory-phase constructs show increased staining intensity within glandular epithelium (GE), consistent with increased mucin and glycosaminoglycan content. **(C) I**mmunohistochemical staining for progestogen-associated endometrial protein (PAEP), showing PAEP-positive GE in secretory-phase MATCH and absence of detectable PAEP staining under proliferative-phase conditions. **(D)** Immunofluorescence (IF) staining for phosphorylated ezrin (magenta), showing dome-shaped apical protrusions resembling pinopodes on the luminal epithelium (LE) of secretory-phase MATCH. These structures were not observed under proliferative-phase conditions. Nuclei were counterstained with DAPI (grey) **(E)** IF staining of acetylated α-tubulin (cilia; magenta), E-cadherin (cyan), and nuclei (DAPI; grey), showing cilia within the LE and GE under both proliferative- and secretory-phase conditions. **(F)** RT-qPCR analysis of genes associated with secretory-phase differentiation, endometrial receptivity and stromal decidualization. Expression of PAEP, SPP1, IGFBP1, PRL, PGR, ESR1, CXCL14, and LIF was assessed in whole MATCH constructs under secretory-phase (E2 + P4 + cAMP) conditions relative to proliferative-phase conditions (E2). Data are presented as log_2_ fold change. Bars indicate mean ± SEM. (**G**) Quantification of GE area (mm^2^) in proliferative-phase (day 8) and secretory phase (day 8 and day 12) MATCH constructs. Data are presented as median with IQR. (**H**) Quantification of the total number of GE structures in proliferative-phase (day 8) and secretory-phase (day 8 and day 12) MATCH constructs. Data are presented as mean ± SD. (**I**) Quantification of glandular-like structure (GLS) invagination depth under proliferative- and secretory-phase conditions. (**J**) Quantification of GLS area under proliferative- and secretory-phase conditions (**K**) Quantification of overall MATCH thickness under proliferative- and secretory-phase conditions. Statistical significance was determined using a two-tailed unpaired t-test (**F, I-K**) or using one-way ANOVA with Tukey’s multiple comparisons test (**G, H**). ** P ≤ 0.01, *** P ≤ 0.001, **** P ≤ 0.0001.

Additionally, secretory-phase stimulation induced dome-shaped apical protrusions on LE cells, morphologically resembling pinopodes observed during the window of implantation (**Figure 4D**). Furthermore, multi-ciliated cells were abundantly present in GLS, GE, and LE under proliferative conditions, and were maintained following secretory differentiation (**Figure 4E**).

These morphological changes were accompanied by altered expression of genes associated with endometrial receptivity and hormonal responsiveness. Secretory phase stimulation significantly increased expression of the receptivity-associated genes *PAEP, SPP1, LIF,* and *CXCL14*, while expression of *PGR* and *ESR1* was significantly reduced (**Figure 4F**). Concurrently, significant upregulation of decidualization-associated genes *IGFBP1 and PRL* indicates ESC decidualization (**Figure 4F**).

Secretory-phase differentiation was also associated with structural changes within MATCH. The mean area of embedded GE structures increased significantly following prolonged secretory-phase stimulation, whereas their number remained unchanged (**Figure 4G, H; Supplementary Figure S3B**). In contrast, GLS depth and area were comparable between proliferative and secretory-phase conditions (**Figure 4I, J**). Overall, tissue thickness was significantly greater in secretory-phase constructs than in proliferative-phase constructs (348.9 ± 97.5 µm versus 279.0 ± 70.0 µm; mean ± SD; **Figure 4K**).

Collectively, these findings demonstrate that MATCH responds to sequential hormonal stimulation by acquiring morphological and molecular characteristics of the secretory-phase endometrium, including features associated with endometrial receptivity and stromal decidualization.

### MATCH supports ECFC-driven assembly of microvascular-like networks

To investigate the potential for vascularization, ECFCs characterized by CD31 expression (**Figure 5A**) were incorporated into the stromal compartment of MATCH. Prior to incorporation, ECFC angiogenic capacity was assessed in MATCH culture medium supplemented with angiogenic factors VEGF and bFGF. ECFCs formed networks comparable to those observed in conventional endothelial growth medium (EGM-2), demonstrating that the supplemented MATCH culture medium was compatible with endothelial network formation (**Supplementary Figure S4A-C**).

**Figure 5.**
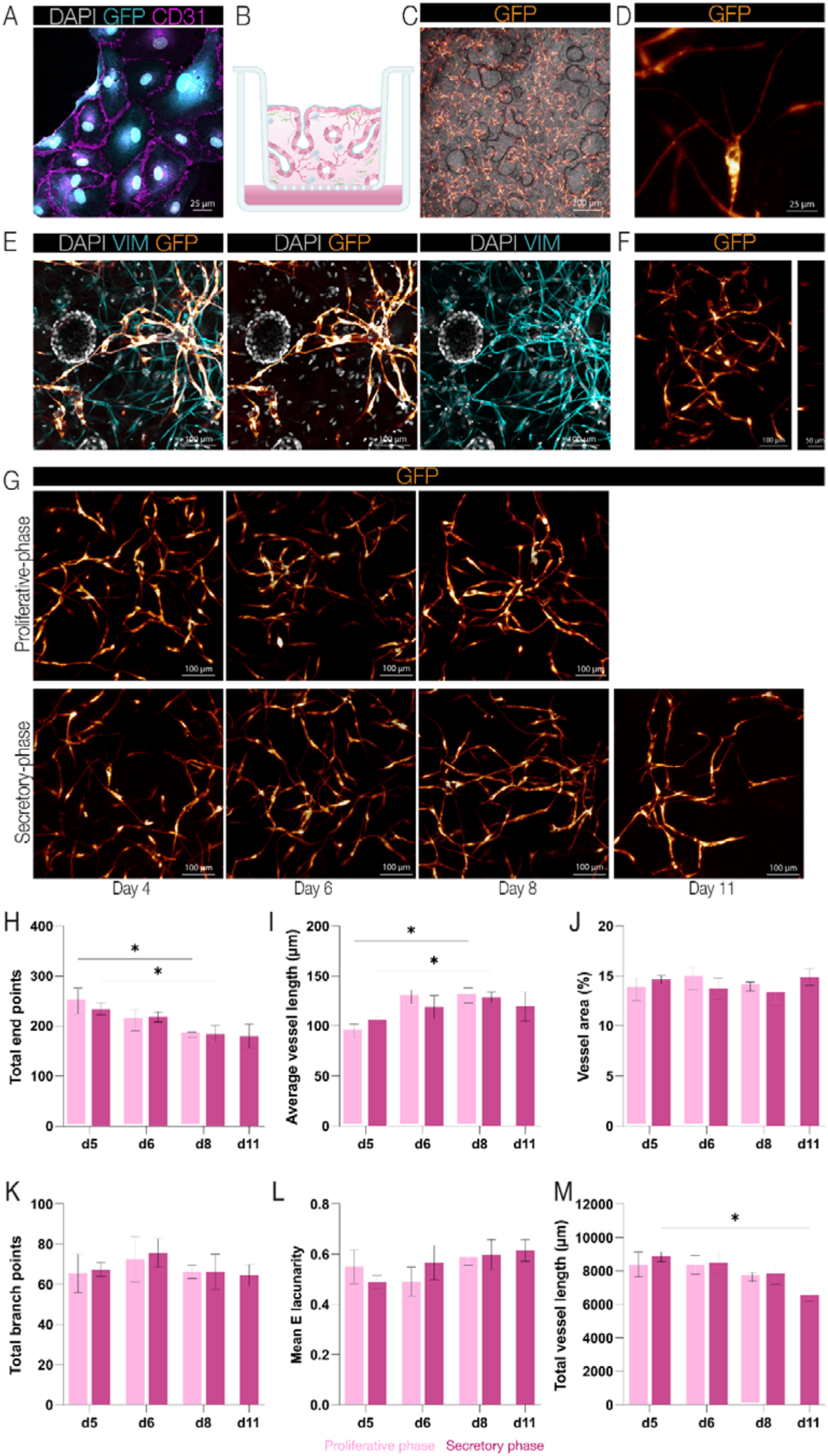
MATCH supports formation and maintenance of ECFC-derived endothelial networks. **(A)** Immunofluorescence (IF) staining of green fluorescent protein (GFP)-expressing endothelial colony-forming cells (ECFCs; cyan) for the endothelial marker CD31 (magenta). Nuclei were counterstained with DAPI (grey). **(B)** Schematic overview of ECFC incorporation into MATCH. GFP-expressing ECFCs were embedded within the Collagen I-Matrigel hydrogel together with endometrial stromal cells (ESCs), uterine natural killer (uNK) cells, and endometrial epithelial organoids (EEOs). **(C)** Representative brightfield and fluorescence overlay showing an ECFC-derived endothelial network (GFP-ECFCs; orange) extending throughout the stromal compartment and surrounding embedded glandular epithelial (GE) structures). **(D)** Representative fluorescence image showing ECFCs with tip-cell-like morphology (GFP-ECFCs; orange). **(E)** Confocal image of a lumen-containing endothelial formed by GFP-expressing ECFCs (orange) within the vimentin-positive (VIM; cyan) stromal compartment. Nuclei were counterstained with DAPI (grey). (**F**) Orthogonal view of lumen-containing endothelial structure formed by GFP-ECFCs (orange). **(G)** Representative fluorescence images of ECFC-derived networks (GFP; orange) cultured under proliferative- (E2) and secretory-phase (E2 + P4 + cAMP) conditions on days 5, 6, 8 and 11. **(H-M)** AngioTool morphometric analysis of ECFC-derived endothelial networks cultured under proliferative-phase and secretory-phase conditions. Quantification of (**H**) total number of endpoints, (**I**) average vessel length (µm), (**J**) vessel area (%), (**K**) total number of branch points, (**L**) mean lacunarity, and (**M**) total vessel length (µm). Data are presented as mean ± SEM. Statistical significance was determined using a two-way ANOVA with Tukey’s multiple-comparison test. * P ≤ 0.05.

Following incorporation into MATCH, GFP-expressing ECFCs self-organized into interconnected microvascular-like networks that extended throughout the stromal compartment and were closely associated with GE structures (**Figure 5C**). The resulting networks displayed characteristic features of angiogenic sprouting, including tip-cell morphology (**Figure 5D**). Confocal imaging revealed lumen-containing endothelial structures within the networks, as visualized by orthogonal reconstruction (**Figure 5F**).

To assess vascular network formation and stability, ECFC networks were analyzed over time under proliferative- and secretory-phase conditions (**Figure 5G-M**). Quantitative analysis revealed progressive remodeling of the ECFC networks between day 5 and day 8, characterized by a significant decrease in vessel endpoints and a significant increase in average vessel length (**Figure 5H, I**), consistent with network maturation. In contrast, vessel area, number of branch points, and lacunarity remained stable throughout the culture (**Figure 5J-L**), indicating maintenance of a uniformly distributed vascular network. Total vessel length remained stable between days 5 and 8 but showed a modest decrease by day 11 under secretory-phase conditions (**Figure 5M**). Importantly, no evidence of vascular regression was observed under proliferative- and secretory-phase hormonal conditions.

These findings demonstrate that MATCH supports incorporation of allogeneic ECFCs and their self-assembly into stable, lumen-containing microvascular-like networks that are maintained under both proliferative- and secretory-phase conditions.

### MATCH supports blastoid attachment and implantation

To investigate whether MATCH supports early implantation-associated events, fluorescently labelled human blastoids (H2B-mNeonGreen or H2B-iRFP/LifeAct-GFP) were transferred onto the LE of proliferative- and secretory-phase MATCH constructs (**Figure 6A, B**). Immediately following transfer, blastoids were observed on the LE surface, confirming successful deposition onto MATCH (**Supplementary Figure S5A**). At 48 h after transfer, blastoid attachment was significantly more frequent in secretory-phase MATCH constructs than in proliferative-phase constructs (63.3% versus 8.9%, respectively; **Figure 6C**), indicating that the hormone-induced differentiation of MATCH promotes blastoid attachment.

**Figure 6:**
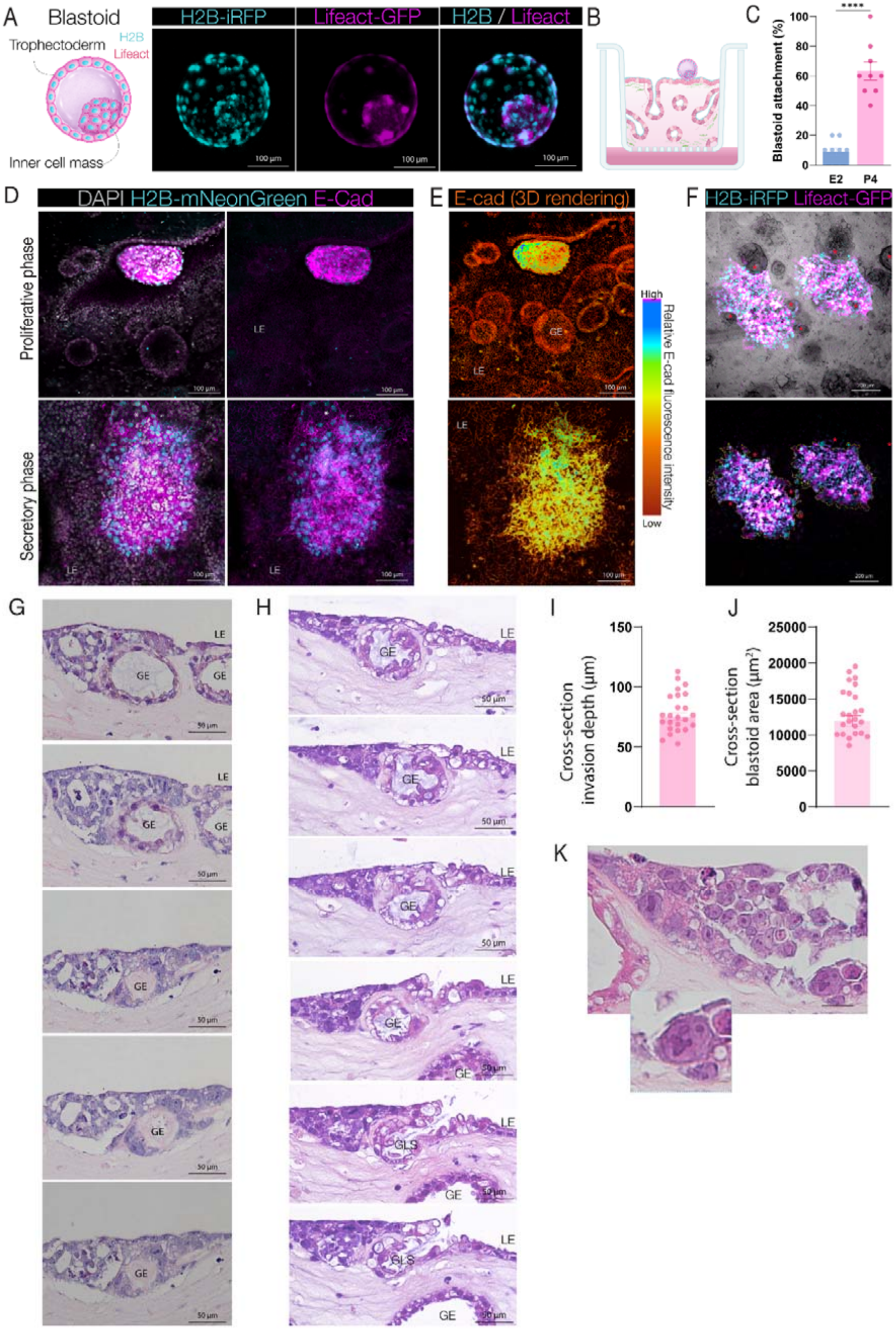
MATCH supports blastoid attachment, outgrowth, and invasion. **(A)** Schematic overview of a human blastoid, a stem cell-derived model of the human blastocyst containing inner cell mass and trophectoderm compartments. Representative fluorescence image of a blastoid expressing H2B-iRFP (nuclei; cyan) and LifeAct-GFP (F-actin; magenta). **(B)** Schematic overview of blastoid transfer onto MATCH. Created with BioRender. **(C)** Blastoid attachment rate 48 h after transfer onto proliferative- and secretory phase MATCH constructs. **(D)** Representative immunofluorescence (IF) images of blastoids attached to proliferative-phase (top) and secretory-phase (bottom) MATCH constructs. Blastoid-derived nuclei were identified by H2B-mNeonGreen (cyan), E-cadherin was visualized in magenta, and nuclei were counterstained with DAPI (grey). Blastoids under proliferative-phase conditions retained a compact morphology, whereas those under secretory-phase conditions exhibited extensive outgrowth, with H2B-positive nuclei distributed beyond the central blastoid mass. The surrounding luminal epithelium (LE) remained identifiable by E-cadherin (magenta) positive training. **(E)** Representative 3D volume renderings of E-cadherin fluorescence from proliferative-phase (top) and secretory-phase (bottom) MATCH constructs, highlighting the polygonal organization of the LE surrounding attached blastoids. Renderings were generated using the Volume Viewer plugin of ImageJ with tricubic smooth interpolation and the Spectrum lookup table (LUT). Pseudocolors represent relative fluorescence intensity. (**F**) Representative brightfield and fluorescence overlay (top) and corresponding fluorescence-only image (bottom) showing blastoid-derived outgrowth extending around embedded glandular epithelium (GE) structures (red asterisks) in secretory-phase MATCH. Blastoid-derived nuclei were labelled with H2B-iRFP (cyan), and F-actin was visualized using LifeAct-GFP (magenta). Red asterisks indicate corresponding GE locations in both images. The yellow outline indicates the approximate extent of blastoid-associated fluorescence. (**G-H**) Representative serial hematoxylin and eosin (H&E)-stained sections of a blastoid that invaded secretory-phase MATCH. Internal cavity-like structures are indicated by asterisks, and multinucleated cells are indicated by arrowheads (**I-J**) Quantification of blastoid invasion (**I**) depth and (**J**) area into the stromal compartment. Data are presented as mean ± SD. (**K**) Representative high-magnification H&E image of blastoid-associated tissue. The cyan box highlights a region containing closely grouped nuclei within an apparently continuous cytoplasmic compartment, suggestive of multinucleation.

Following attachment, blastoids cultured on secretory-phase MATCH exhibited extensive outgrowth across the luminal surface, whereas those cultured on proliferative-phase MATCH retained a compact morphology (**Figure 6D**). On secretory-phase MATCH, H2B-labelled blastoid-derived nuclei extended beyond the central blastoid mass, accompanied by a broader distribution of E-cadherin-positive cellular structures (**Figure 6D**). 3D volume rendering of E-cadherin fluorescence further highlighted the characteristic polygonal organization of the LE surrounding, alongside E-cadherin-positive cellular extensions projecting outward from the central blastoid region (**Figure 6E**). Additionally, blastoid-derived outgrowth extended around embedded GE structures, as reflected by the spatial distribution of fluorescently labelled cells (**Figure 6F**).

Histological analysis revealed blastoid-derived tissue extending into the underlying stromal compartment and around embedded GE structures (**Figure 6G, H**) containing irregular borders of the blastoid-derived tissue (**Figure 6G, H**). The invading blastoids extended a mean distance of 75 ± 17 µm into the stromal compartment and had a mean cross-sectional area of approximately 12,000 ± 4,200 µm^2^ (**Figure 6I, J**). Furthermore, multiple cavity-like spaces within blastoid-associated tissue were identified (Figure 6G, H). Regions containing closely grouped nuclei within apparent continuous cytoplasmic compartments were observed, suggestive of multinucleation (**Figure 6G, H, K**).

Together, these findings demonstrate that MATCH supports early implantation-associated events, including hormone-dependent blastoid attachment, outgrowth, and invasion into the stromal compartment. Furthermore, the architecture of MATCH enabled visualization of spatial organization of blastoids within the stromal compartment, including GE and GLS structures.

## Discussion

Here, we established MATCH, a patient-derived 3D endometrial model generated entirely from MF-derived epithelial, stromal, and uNK cells. MATCH recapitulates key structural and functional features of the human endometrium, including distinct luminal and glandular epithelial compartments, hormonal responsiveness, and support of blastoid attachment and invasion. Furthermore, incorporation of ECFCs enabled the formation of interconnected capillary-like networks, extending the cellular complexity of the model.

A distinguishing feature of MATCH is the reconstruction of an endometrial environment from epithelial, stromal, and uNK cells obtained from a single MF collection. Although MF-derived epithelial organoids and stromal cells have previously been established (Cindrova-Davies *et al*., 2021; Hewitt *et al*., 2023), MATCH extends these approaches by integrating them with autologous immune cells in an architecturally organized implantation model. Unlike endometrial biopsies, MF collection is non-invasive and can be repeated across menstrual cycles without additional invasive procedures. This autologous design is particularly relevant to implantation, in which the maternal immune system must accommodate a semi-allogeneic embryo (Cha *et al*., 2012; Muter *et al*., 2023). Combining endometrial cell populations from different donors could introduce additional allogeneic immune recognition, potentially confounding the interpretation of maternal-embryonic interactions (Petrus-Reurer *et al*., 2025). This is particularly relevant to uNK cells, whose responses are influenced by interactions between killer-cell immunoglobulin-like receptors (KIRs) and human leukocyte antigen (HLA) molecules (Alecsandru and García-velasco, 2017; Fu *et al*., 2017). KIR-HLA interactions between maternal uNK cells and invading fetal trophoblast cells have been implicated in implantation and placentation success (Alecsandru *et al*., 2020).

The isolation of uNK cells from MF offers opportunities beyond their incorporation into MATCH. Unlike peripheral blood NK cells, uNK cells exhibit distinct functional characteristics that cannot be recapitulated using peripheral blood NK cells, most importantly uNK cells are non-cytotoxic (Manaster and Mandelboim, 2008; Manaster *et al*., 2008). Biopsy-derived uNK cells, incorporated into microfluidic models have demonstrated that uNK cells promote EVT invasion Park et al., (2022). These findings highlight the added value of incorporating MF-derived uNK cells into MATCH, enabling further investigation of maternal immune contribution to blastoid attachment and stromal invasion. Although uNK cell functionality was not directly assessed in the present study, their inclusion expands the potential of MATCH to investigate immune-mediated processes during early implantation.

Beyond its cellular composition, MATCH reproduced distinct features of native endometrial architecture. Embedded FOXA2-positive glandular epithelial structures were spatially separated from luminal epithelium, consistent with the compartmental organization of the human endometrium (Kelleher *et al*., 2019a). Additionally, MATCH formed gland-like epithelial invaginations that remained continuous with the luminal surface epithelium, resembling the anatomical organization of native endometrial glands. These structural features were accompanied by hormone-dependent differentiation. Secretory phase stimulation included glandular PAEP expression and formation of supranuclear vacuoles, canonical characteristics of secretory endometrial glands (Deligdisch, 2000), while luminal epithelium developed apical protrusions resembling pinopodes (Nikas and Makrigiannakis, 2003). In vivo, endometrial glands contribute to uterine secretory environment by producing factors that support embryo attachment and development (Filant and Spencer, 2014; Kelleher *et al*., 2019b). Although gland-derived signalling was not directly assessed, the continuity between gland-like invaginations and the luminal surface provides a physiologically relevant architecture for investigating how glandular secretions may influence embryo–endometrial interactions.

The incorporation of allogeneic ECFCs demonstrated that MATCH can also support endothelial network formation within its stromal compartment. ECFCs self-organized into interconnected, lumen-containing capillary-like networks that persisted under both proliferative- and secretory-phase conditions. This is relevant because vascular development and remodelling are integral to endometrial physiology and early implantation (Cicinelli *et al*., 2004; Massri *et al*., 2023). Previous endometrial models have also demonstrated endothelial network formation, including hormone-associated changes in vascular organization (Ahn *et al*., 2021). In contrast, MATCH supported the persistence of interconnected networks during sequential hormonal treatment, although a modest reduction in total vessel length was observed by day 11 under secretory-phase conditions. Differences in culture duration and hormonal treatment protocols limit direct comparisons between these findings. Importantly, the ECFCs were derived from an allogeneic source, as obtaining and expanding sufficient autologous endothelial cells remains technically challenging. Furthermore, perfusion of the resulting networks was not established. Nevertheless, their incorporation demonstrates the modularity of MATCH and provides a foundation for investigating vascular contributions to endometrial physiology and implantation.

Beyond tissue reconstruction, MATCH supported hormone-dependent blastoid attachment and subsequent stromal invasion. Attachment increased from 8.9% under proliferative-phase conditions to 63.3% following secretory-phase differentiation, consistent with the acquisition of receptivity-associated phenotype. Similar attachment rates under secretory-phase conditions have been reported in other endometrial implantation models, ranging from 54-58% (Shibata *et al*., 2024; Li *et al*., 2026; Molè *et al*., 2026). However, differences in hormonal treatment protocols complicate direct comparisons. Notably, Shibata et al., reported approximately 43% attachment without hormonal stimulation, whereas attachment under estradiol-only conditions was not reported. These observations highlight the need to further investigate how hormonal conditions influence endometrial selectivity for blastoid attachment across experimental systems. Following attachment, blastoids exhibited outgrowth and invasion into the underlying stromal compartment, with blastoid derived tissue extending around embedded glandular epithelial structures. Cavity-like spaces were also observed within the invading tissue, morphologically resembling lacunae described early implantation (Hertig *et al*., 1956; Enders, 1989; Molè *et al*., 2026), although their identity remains uncertain. Notably, blastoids do not reproduce all aspects of human embryo development. Whether they faithfully model embryo-endometrium interactions remains unsolved (Shahbazi and Pasque, 2024; Zhao *et al*., 2025; Sasaki and Yanagida, 2026). As trophoblast differentiation following attachment was not assessed, these findings should be interpreted as implantation-associated events rather than evidence of complete physiological implantation. Importantly, the contribution of MATCH lies not in demonstrating blastoid attachment or invasion for the first time, but in supporting these processes within an architecturally organized endometrial environment containing autologous epithelial, stromal, and immune cells.

The non-invasive origin and autologous composition of MATCH offer opportunities to investigate individual variation in endometrial biology. Repeated MF collection could facilitate longitudinal comparisons of hormonal responsiveness, decidualization, and implantation-associated processes across menstrual cycles. Comparison between donors could help identify differences associated with infertility and recurrent implantation failure. Combining MATCH with genetically characterized embryo models could additionally enable controlled investigation of maternal–embryonic compatibility, including HLA-matched and mismatched conditions and their potential influence on immune recognition. Such applications require validation across larger donor cohorts, including assessment of model reproducibility and the stability of donor-specific characteristics across successive collections.

In conclusion, MATCH provides a modular, menstrual fluid-derived 3D endometrial model that integrates physiologically relevant tissue architecture, hormonal responsiveness, autologous immune cells, while supporting embryo attachment. Its compatibility with endothelial network formation further expands its experimental capabilities. By enabling the investigation of implantation-associated processes within an autologous maternal endometrial environment reconstructed from a single non-invasive sample, MATCH provides a platform for studying individual variation in embryo–endometrial interactions and exploring mechanisms underlying impaired implantation.

## Supporting information

Supplementary File STL 3D ring

## Data availability statement

The data underlying this article will be shared on request to the corresponding author.

## Acknowledgements

The authors wish to thank the women who donated tissue or menstrual blood for endometrial cell isolation. We thank YONI for providing us with menstrual cups. We thank Yasuhiro Takashima and WiCell Research Institute for providing the H9 cell line. We would like to thank M. van Hoesel and M. Veldkamp for their pioneering work on the Transwell model in our lab.

## Authors’ roles

J.B and G.S. conceived the study; G.S supervised the project; J.B. designed and performed the experiments. J.B analyzed data. T.N., K.S., J.M, and D.G. helped with experiments. J.B and G.S. wrote the manuscript. G.S, W.V., T.N., K.S., J.M, and D.G. critically revised the manuscript.

## Funding

This research was supported by a research grant from Merck BV, The Netherlands, an affiliate of Merck KgaA, Darmstadt, Germany (CrossRef Funder ID 10.13039/100009945). J.B is supported by Merck. G.S is supported by Merck and departmental funds. T.N. was supported by ZonMW under PSIDER grant number 10250022120003 to K.F.S. and the Hubrecht Institute. W.V., J.M., and D.G. are supported by departmental funds.

## Disclosures

W.V. reports institutional research support grants from Besins, Ferring, Merck, IBSA; no personal fees: speaker’s and consultancy fees from Cooper Surgical, Cook, Gedeon Richter, Ferring, Merck, and Goodlife exclusively to the institutional scientific account. G.S. reports institutional research support grants from IBSA. No personal fees, no consultancy fees.

## Notes

### Competing Interest Statement

The authors have declared no competing interest.

