## Supplementary Information for "Autologous Reconstruction of the Human Endometrium from Menstrual Fluid Supports Blastoid Implantation"

**Supplementary Figures S1, S2, S3, S4**

**Supplementary Tables S1, S2, S3, S4, S5, S6, S7, S8, S9**

**Supplementary Materials and Methods**

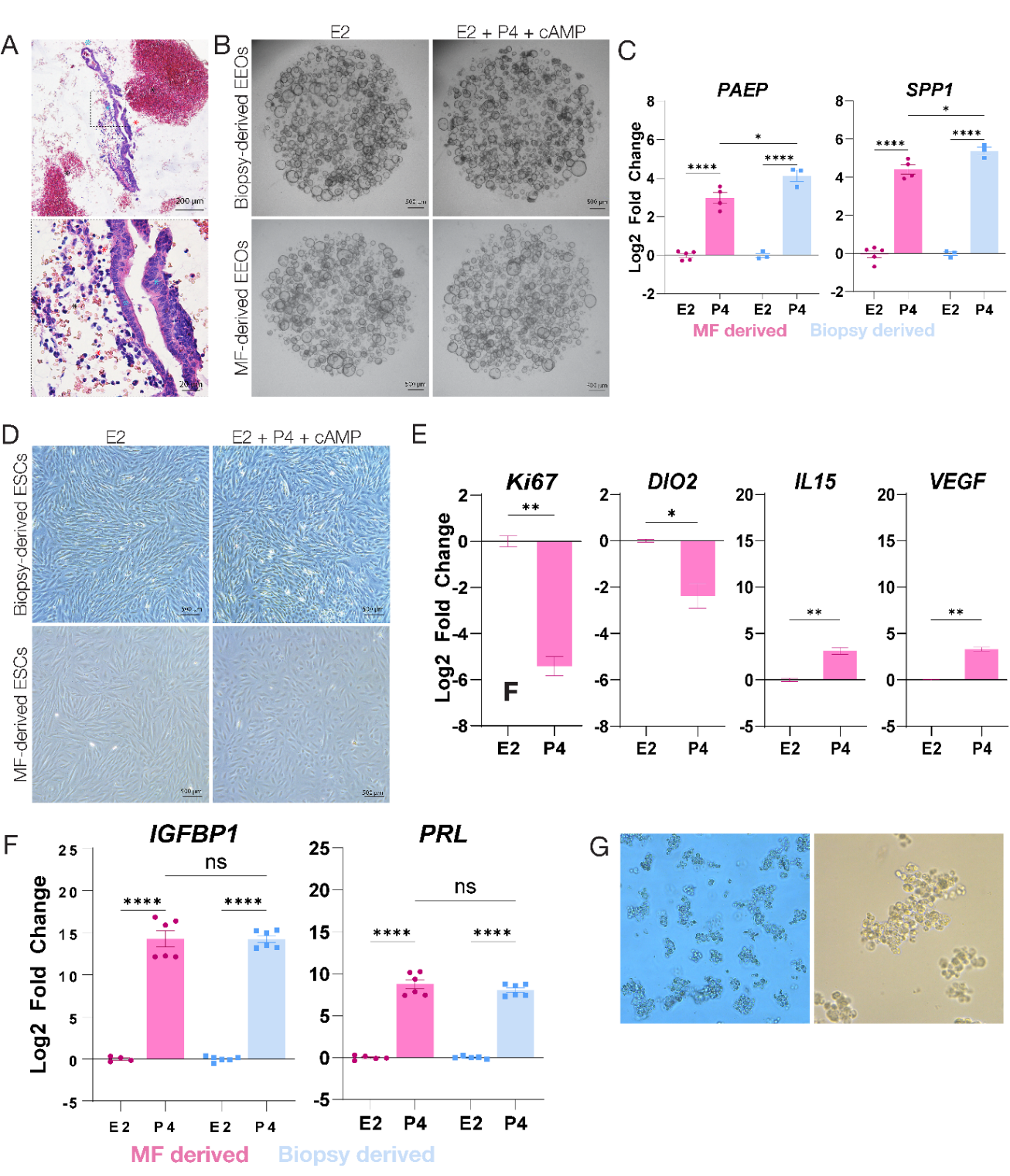

**Supplementary Figure S1. Characterization of endometrial epithelial, stromal and uterine natural killer (uNK) cells derived from menstrual fluid (MF).** (**A**) Representative hematoxylin and eosin (H&E) image of menstrual fluid showing a glandular structure containing epithelial and stromal cells, surrounded by immune cells and erythrocytes. (**B**) Representative brightfield images of biopsy- and MF-derived endometrial epithelial organoids (EEOs) cultured under proliferative (E2) and secretory (E2+P4+cAMP) conditions. (**C**) Expression of the endometrial receptivity markers *PAEP* and *SPP1* in biopsy- and MF-derived EEOs cultured under proliferative and secretory conditions. (**D**) Representative brightfield images of biopsy- and MF-derived endometrial stromal cells (ESCs) cultured under proliferative and secretory conditions. (**E**) Expression of decidualization markers Ki67, DIO2, IL15, and VEGF in MF-derived ESCs cultured under proliferative and secretory phase conditions. (**F**) Expression of the decidualization markers *IGFBP1* and *PRL* in biopsy- and MF-derived ESCs cultured under proliferative and secretory conditions. (**G**) Representative image of isolated MF-derived uNK cells.

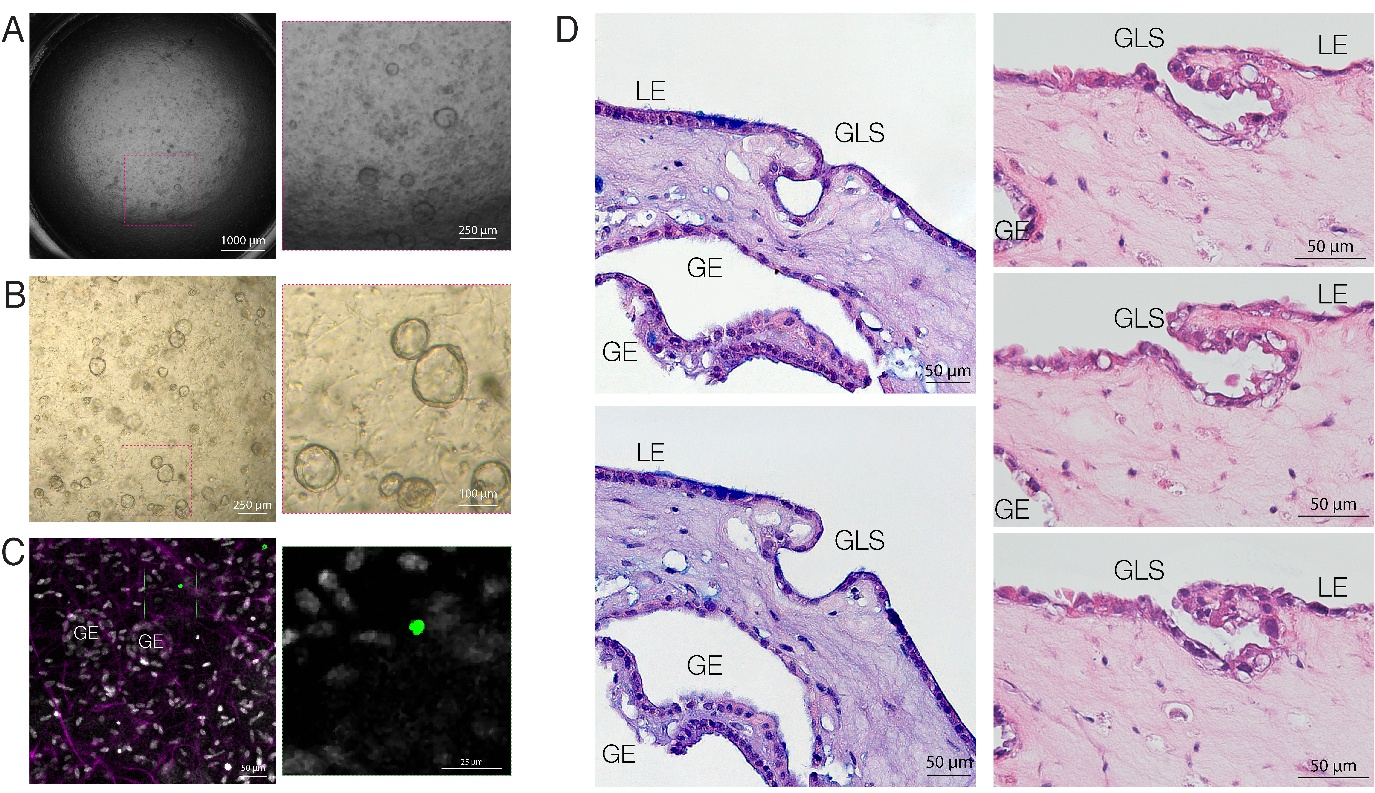

**Supplementary Figure S2. Morphology and cellular composition of the MATCH endometrium model.** (**A**) Representative brightfield image of EEOs incorporated into MATCH after 1 day of culture. (**B**) Representative brightfield image of MATCH after 2 days of culture, showing EEOs embedded in the matrix. (**C**) Immunofluorescent visualization of CD56-positive uNK cells (green) within MATCH. (**D**) Representative images of gland-like structures (GLS) continuous with the luminal epithelium (LE), and distinct from embedded glandular epithelium (GE).

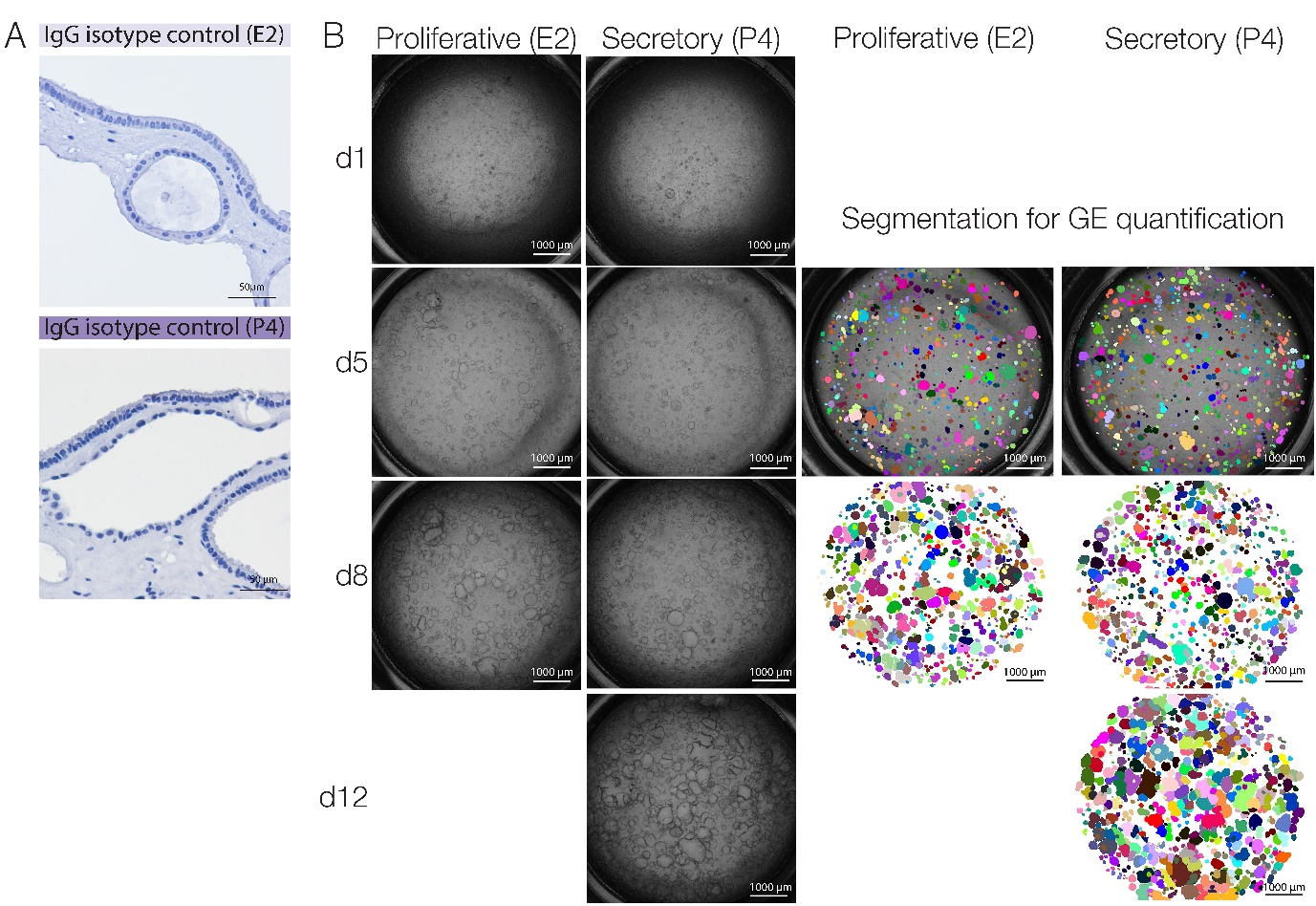

**Supplementary Figure S3. MATCH undergoes a proliferative-to-secretory transition following hormonal stimulation.** (**A**) IgG isotype control staining corresponding to PAEP immunohistochemistry under proliferative (E2) and secretory (E2+P4+cAMP) conditions. (**B**) Representative brightfield images of MATCH throughout 12 days of culture and corresponding glandular epithelium (GE) segmentation performed using the SAMJ plugin in Fiji/ImageJ.

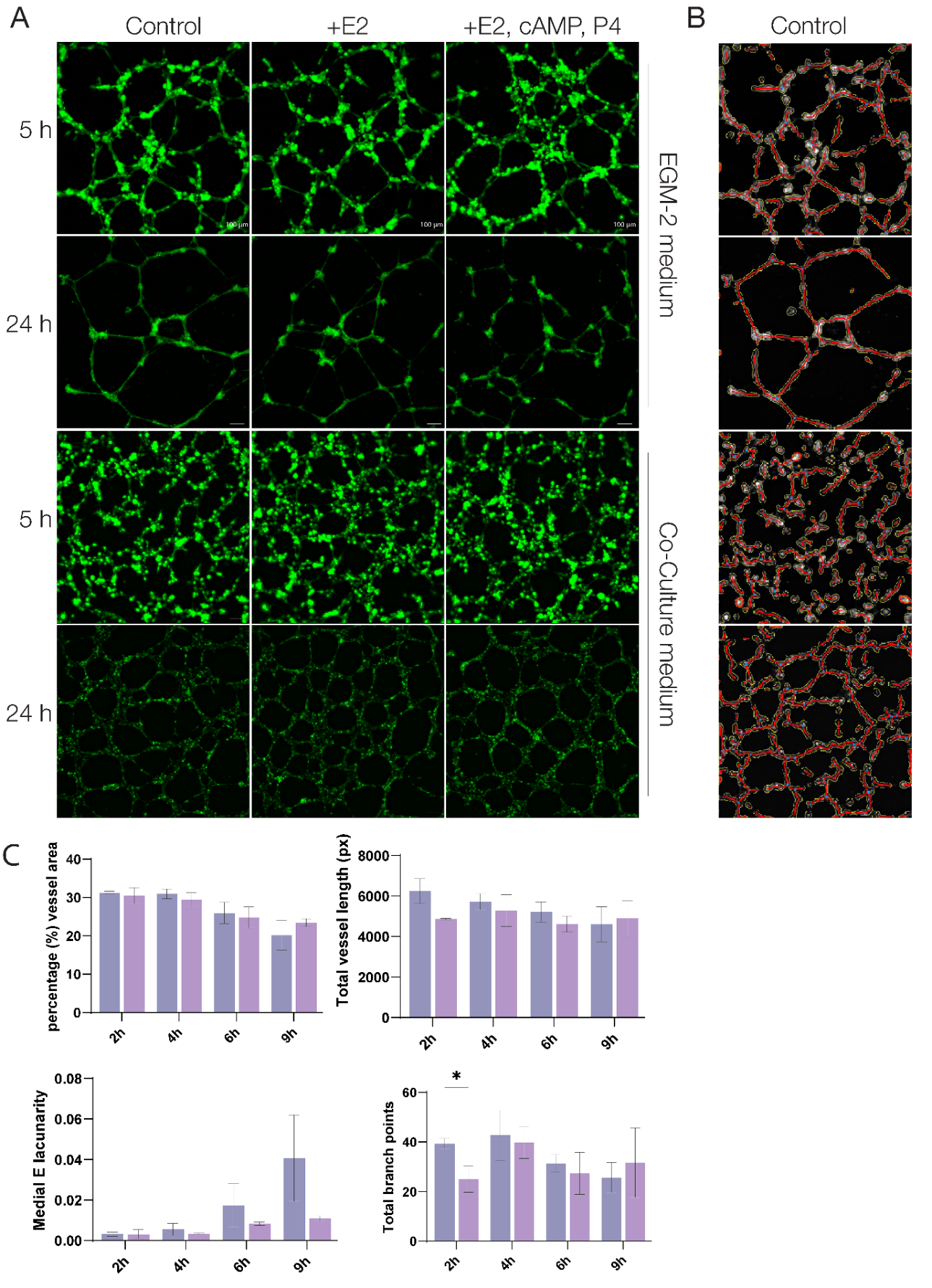

**Supplementary Figure S4. MATCH supports the formation and maintenance of ECFC-derived microvascular networks.** (**A**) Representative Matrigel angiogenesis assay of endothelial colony-forming cells (ECFCs) cultured in MATCH medium supplemented with angiogenic factors or conventional endothelial growth medium (EGM-2). (**B**) Representative output of AngioTool vessel network analysis. (**C**) Quantification of vessel area, total vessel length and lacunarity determined using AngioTool. Purple indicates EGM-2; pink indicates MATCH co-culture medium.

### Supplementary Table S1: Menstrual Fluid and Biopsy Donor Demographics

|  | | **MF donors** | | **Biopsy donors** | |
| --- | --- | --- | --- | --- | --- |
|  |  | **N = 2** | **100%** | **N = 3** | **100%** |
| **Female age - years** | | 33.5 (+- 7.8) | - | 35 (+- 5.0) | - |
| **Female BMI – kg/m2** | | 24.65 (+- 0.8) | - | 24,9 (+- 4.2) | - |
| **Smokers** | | 0 | - | 0 | - |
| **Parity** | |  |  |  |  |
|  | **Nulliparous** | 1 | 50% | 0 | - |
|  | **Primiparous** | 0 | - | 2 | 66.66% |
|  | **Multiparous** | 1 | 50% | 1 | 33.33% |
| **ART treatment** | |  |  |  |  |
|  | **IUI** | NA | NA | 2 | 66.66% |
|  | **PGT** | NA | NA | 1 | 33.33% |

### Supplementary Table S2: Menstrual Fluid Collection Medium

| **Charcoal-Stripped Fetal Bovine Serum (CS-FBS)** | | | |
| --- | --- | --- | --- |
| **Product** | **Cat. #** | **Company** | **End conc.** |
| Fetal Bovine Serum | S181H | Biowest, Nuaillé, France | 1X |
| Dextran-charcoal | C6241 | Sigma-Aldrich, St. Louis, MO, USA | 0.25%(w/v) |
| *Incubated for 2 h at 56°C, centrifuged (3000 rpm, 30min, RT), filter sterilized (0.22 µm).* | | | |
| **Menstrual Fluid (MF) collection medium** | | | |
| **Product** | **Cat. #** | **Company** | **End conc.** |
| RPMI 1640 | 11875093 | Gibco, Waltham, MA, USA | 1X |
| CS-FBS | See above | | 10% |
| Penicillin-Streptomycin | 15140122 | Gibco, Waltham, MA, USA | 2% |
| HEPES | 15630080 | Gibco, Waltham, MA, USA | 1x |
| GlutaMAX | 35050061 | Gibco, Waltham, MA, USA | 1X |
| Sodium Pyruvate | 11360070 | Gibco, Waltham, MA, USA | 1x |

### Supplementary Table S3: Digestion Medium

| **Digestion Medium** | | | |
| --- | --- | --- | --- |
| **Product** | **Cat. #** | **Company** | **End conc.** |
| Advanced DMEM/F-12 | 12634010 | Gibco, Waltham, MA, USA | 1x |
| Penicillin-Streptomycin | 15140122 | Gibco, Waltham, MA, USA | 1% |
| HEPES | 15630080 | Gibco, Waltham, MA, USA | 1x |
| GlutaMAX | 35050061 | Gibco, Waltham, MA, USA | 1x |
| Collagenase Type IV | 17104019 | Gibco, Waltham, MA, USA | 1 mg/mL |
| Y-27632 | ab120129 | Abcam, Cambridge, UK | 5 µM |
| DNase I | 11284932001 | Sigma-Aldrich, St. Louis, MO, USA | 0.1 mg/mL |
| calcium chloride | C7902-500 | Sigma-Aldrich, St. Louis, MO, USA | 3 mM |
| magnesium chloride | 63068-250G | Sigma-Aldrich, St. Louis, MO, USA | 5 mM |

### Supplementary Table S4: Endometrial Epithelial Organoid (EEO) Expansion Medium (ExM)

| **EEO- Expansion Medium** | | | |
| --- | --- | --- | --- |
| **Product** | **Cat. #** | **Company** | **End conc.** |
| Advanced DMEM/F-12 | 12634010 | Gibco, Waltham, MA, USA | 1x |
| Penicillin-Streptomycin | 15140122 | Gibco, Waltham, MA, USA | 1% |
| HEPES | 15630080 | Gibco, Waltham, MA, USA | 1x |
| GlutaMAX | 35050061 | Gibco, Waltham, MA, USA | 1x |
| R-human r-spondin 1 | Qk006 | Qkine, Cambridge, UK | 250 ng/ml |
| Noggin conditioned medium | - | Home made | 10% |
| R-human EGF | 100-47 | Peprotech, Cranbury, NJ, USA | 50 ng/ml |
| R-human FGF-10 | 100-26 | Peprotech, Cranbury, NJ, USA | 50 ng/ml |
| R-human FGF basic | 234FSE | R&D Systems, Minneapolis, MN, USA | 2 ng/ml |
| Nicotinamide | N0636 | Sigma-Aldrich, St. Louis, MO, USA | 1 mM |
| N-Acetyl-L-cysteine | A9165 | Sigma-Aldrich, St. Louis, MO, USA | 1.25 mM |
| B-27 supplement without vitamin A | 12587010 | Thermo Fisher Scientific, Waltham, MA, USA | 1x |
| N-2 supplement | 17502048 | Thermo Fisher Scientific, Waltham, MA, USA | 1x |
| A83-01 | 2939 | Tocris, Bristol, UK | 0.5 µM |
| SB202190 | S7067 | Sigma-Aldrich, St. Louis, MO, USA | 10 µM |
| Insulin-Transferrin-Selenium | 41400045 | Thermo Fisher Scientific, Waltham, MA, USA | 1x |
| Primocin | ant-pm-2 | Invivogen, San Diego, CA, USA | 100 µg/ml |

*R: Recombinant*

### Supplementary Table S5: Endometrial Stromal Cell (ESC) culture medium

| **ESC expansion medium (ESC-ExM)** | | | |
| --- | --- | --- | --- |
| **Product** | **Cat. #** | **Company** | **End conc.** |
| Advanced DMEM/F-12 | 12634010 | Gibco, Waltham, MA, USA | 1x |
| CS-FBS | See Supplementary Table S2 for protocol | | 10% |
| Penicillin-Streptomycin | 15140122 | Gibco, Waltham, MA, USA | 1% |
| HEPES | 15630080 | Gibco, Waltham, MA, USA | 1x |
| GlutaMAX | 35050061 | Gibco, Waltham, MA, USA | 1X |
| Insulin | I9278 | Sigma-Aldrich, St. Louis, MO, USA | 1.77 µg/mL |
| 17β-estradiol | E2758 | Sigma-Aldrich, St. Louis, MO, USA | 1 nM |
| **ESC proliferative phase medium (ESC-E2)** | | | |
| **Product** | **Cat. #** | **Company** | **End conc.** |
| Advanced DMEM/F-12 | 12634010 | Gibco, Waltham, MA, USA | 1x |
| CS-FBS | See Supplementary Table S2 for protocol | | 2% |
| Penicillin-Streptomycin | 15140122 | Gibco, Waltham, MA, USA | 1% |
| 17β-estradiol | E2758 | Sigma-Aldrich, St. Louis, MO, USA | 1 mM |
| **ESC decidualization medium (ESC-decidualization)** | | | |
| **Product** | **Cat. #** | **Company** | **End conc.** |
| Advanced DMEM/F-12 | 12634010 | Gibco, Waltham, MA, USA | 1x |
| CS-FBS | See Supplementary Table S2 for protocol | | 2% |
| Penicillin-Streptomycin | 15140122 | Gibco, Waltham, MA, USA | 1% |
| Progesterone (P4) | P8783 | Sigma-Aldrich, St. Louis, MO, USA | 1 µM |
| 8-Bromoadenosine 3’, 5’-cyclic monophosphate (cAMP) | B5386 | Merck, Darmstadt, Germany | 0.5 mM |

### Supplementary Table S6: Blastoid culture medium

| **N2B27 basal medium** | | | |
| --- | --- | --- | --- |
| **Product** | **Cat. #** | **Company** | **End conc.** |
| DMEM/F-12 | 12634010 | Gibco, Waltham, MA, USA | 50% |
| Neurobasal medium | 21103049 | Gibco, Waltham, MA, USA | 50% |
| B-27 supplement | 17504044 | Thermo Fisher Scientific, Waltham, MA, USA | 0.5x |
| N-2 supplement | 17502048 | Thermo Fisher Scientific, Waltham, MA, USA | 0.5x |
| GlutaMAX | 35050061 | Gibco, Waltham, MA, USA | 1x |
| Sodium Pyruvate | 11360039 | Gibco, Waltham, MA, USA | 1x |
| Non-essential amino acids | 11140050 | Gibco, Waltham, MA, USA | 1x |
| HEPES | 15630080 | Gibco, Waltham, MA, USA | 1x |
| 2-Mercaptoethanol | 31350010 | Thermo Fisher Scientific, Waltham, MA, USA | 100 µM |
| Penicillin-Streptomycin | 15140122 | Gibco, Waltham, MA, USA | 0.5x |
| **PXGL medium** | | | |
| **Product** | **Cat. #** | **Company** | **End conc.** |
| N2B27 basal medium | na | na | na |
| PD0325901 | HY-10254 | MedChemExpress, Monmouth Jct., NJ, USA | 1 µM |
| XAV-939 | HY-15147 | MedChemExpress, Monmouth Jct., NJ, USA | 1 µM |
| Gö 6983 | HY-13689 | MedChemExpress, Monmouth Jct., NJ, USA | 2 µM |
| human recombinant LIF | 78055 | Stemcell, Vancouver, Canada | 10 ng/ml |
| **PALLY medium** | | | |
| **Product** | **Cat. #** | **Company** | **End conc.** |
| N2B27 basal medium | na | na | na |
| PD0325901 | HY-10254 | MedChemExpress, Monmouth Jct., NJ, USA | 1 µM |
| A83-01 | HY-10432 | MedChemExpress, Monmouth Jct., NJ, USA | 1 µM |
| 1-oleoyl lysophosphatidic acid sodium salt | 3854 | Tocris, Bristol, UK | 5 µM |
| human recombinant LIF | 78055 | Stemcell, Vancouver, Canada | 10 ng/ml |
| Y-27632 | 72304 | Stemcell, Vancouver, Canada | 10 µM |

### Supplementary Table S7: Blastoid co-culture medium

| **mIVC1** | | | |
| --- | --- | --- | --- |
| **Product** | **Cat. #** | **Company** | **End conc.** |
| Advanced DMEM/F-12 | 12634010 | Gibco, Waltham, MA, USA | - |
| GlutaMAX | 35050061 | Gibco, Waltham, MA, USA | 2x |
| HEPES | 15630080 | Gibco, Waltham, MA, USA | 1x |
| Non-essential amino acids | 11140050 | Gibco, Waltham, MA, USA | 1x |
| Insulin-Transferrin-Selenium | 41400045 | Thermo Fisher Scientific, Waltham, MA, USA | 1x |
| B-27 supplement | 17504044 | Thermo Fisher Scientific, Waltham, MA, USA | 1x |
| N-2 supplement | 17502048 | Thermo Fisher Scientific, Waltham, MA, USA | 1x |
| Nicotinamide | N0636 | Sigma-Aldrich, St. Louis, MO, USA | 10 mM |
| N-Acetyl-L-cysteine | A9165 | Sigma-Aldrich, St. Louis, MO, USA | 1.25 mM |
| CS-FBS | See Supplementary Table S2 for protocol | | 20% |
| Human EGF (hEGF) | 100-47 | Peprotech, Cranbury, NJ, USA | 50 ng/mL |
| Sodium Lactate | 041529.AK | Thermo Fisher Scientific, Waltham, MA, USA | 0.22% |
| Penicillin-Streptomycin | 15140122 | Gibco, Waltham, MA, USA | 1% |
| Y-27630 | ab120129 | Abcam, Cambridge, UK | 10 µM |
| 17β-estradiol | E2758 | Sigma-Aldrich, St. Louis, MO, USA | 10 nM |
| **mIVC2** | | | |
| **Product** | **Cat. #** | **Company** | **End conc.** |
| Advanced DMEM/F-12 | 12634010 | Gibco, Waltham, MA, USA | - |
| GlutaMAX | 35050061 | Gibco, Waltham, MA, USA | 2x |
| HEPES | 15630080 | Gibco, Waltham, MA, USA | 1x |
| Non-essential amino acids | 11140050 | Gibco, Waltham, MA, USA | 1x |
| Insulin-Transferrin-Selenium | 41400045 | Thermo Fisher Scientific, Waltham, MA, USA | 1x |
| B-27 supplement | 17504044 | Thermo Fisher Scientific, Waltham, MA, USA | 1x |
| N-2 supplement | 17502048 | Thermo Fisher Scientific, Waltham, MA, USA | 1x |
| Nicotinamide | N0636 | Sigma-Aldrich, St. Louis, MO, USA | 10 mM |
| N-Acetyl-L-cysteine | A9165 | Sigma-Aldrich, St. Louis, MO, USA | 1.25 mM |
| CS-FBS | See Supplementary Table S2 for protocol | | 30% |
| Human EGF (hEGF) | 100-47 | Peprotech, Cranbury, NJ, USA | 50 ng/mL |
| Sodium Lactate | 041529.AK | Thermo Fisher Scientific, Waltham, MA, USA | 0.22% |
| Penicillin-Streptomycin | 15140122 | Gibco, Waltham, MA, USA | 1% |
| Y-27630 | ab120129 | Abcam, Cambridge, UK | 10 µM |
| GFR reduced Matrigel | CLS356231 | Sigma-Aldrich, St. Louis, MO, USA | 10% |
| 17β-estradiol | E2758 | Sigma-Aldrich, St. Louis, MO, USA | 10 nM |

### Supplementary Table S8: Primer sequences

| **Housekeeping genes** | | |
| --- | --- | --- |
| **Gene** | **Sequence forward primer 5’ > 3’** | **Sequence reverse primer 5’ > 3’** |
| *GAPDH* | TCTCCTCTGACTTCAACAGCGAC | CCCTGTTGCTGTAGCCAAATTC |
| *HPRT1* | TTGCTTTCCTTGGTCAGGCA | TTCGTGGGGTCCTTTTCACC |
| *TOP1* | CAGCGTTCTACCAGGCAAAT | CTGAAATGGGAGAGAGGGAAG |
| **Genes of interest** | | |
| **Gene** | **Sequence forward primer 5’ > 3’** | **Sequence reverse primer 5’ > 3’** |
| *CXCL14* | TCATCACCACCAAGAGCGTG | TTCCAGGCGTTGTACCACTT |
| *DIO2* | ACTCGGTCATTCTGCTCAA | TTCCAGACGCAGCGCAGT |
| *ESR1* | GTCAGTGCCTTGTTGGATGC | CATGTGAACCAGCTCCCTGT |
| *GPX3* | TACGGAGCCCTCACCATTGATG | CAGACCGAATGGTGCAAGCTCT |
| *IGFBP1* | AAGGCACAGGAGACATCAGG | CCATTCCAAGGGTAGACGCA |
| *IL-15* | AAACAGAAGCCAACTGGGTGA | GGGGTGAACATCACTTTCCG |
| *LIF* | CTCGCCCATCACCTCATCTC | GCAGAGCTGTTTCACGCAAA |
| *PAEP* | AGGGTCCACATCACCTCACT | AGTCAGTATCGAGCAGCGTG |
| *PR* | TTGTGTCGAGCTCACAGCGT | AGGGGTTTCACCATCCCTGC |
| *PRL* | ACACTTCTTCCCTTGCCACC | TACTTCCGTGACCAGATGAT |
| *SPP1* | TGCCAGCAACCGAAGTTTTC | CTGGATGTCAGGTCTGCGAA |
| *VEGF* | AAGGAGGAGGGCAGAATCATC | CACCAGGGTCTCGATTGGAT |

### Supplementary Table S9: Primary and Secondary antibodies

| **Primary antibodies Immunofluorescence** | | | | | |
| --- | --- | --- | --- | --- | --- |
| **Marker** | **Host** | **Cat. #** | **Company** | **IHC-IF** | **ICC-IF** |
| Acetylated-α-tubulin | Mouse | T7451 | Sigma-Aldrich, St. Louis, MO, USA | 1:100 | 1:100 |
| CD10 | Mouse | 14-0106-82 | Invitrogen | - | 1:50 |
| CD31 / PECAM1 | Goat | AF3628 | R&D Systems, Minneapolis, MN, USA | - | 1:100 |
| CD56 / NCAM-1 | Goat | AF2408-SP | R&D Systems, Minneapolis, MN, USA | - | 1:50 |
| E-cadherin – Alexa Fluor 647 | Mouse | 560062 | BD Biosciences | 1:100 | 1:100 |
| ESR1 | Rabbit | ab16660 | Abcam, Cambridge, UK | - | 1:50 |
| F-actin- TRITC | Mouse | P1951 | Sigma-Aldrich, St. Louis, MO, USA | - | 1:100 |
| FOXA2 | Rabbit | 701698 | Invitrogen | 1:100 | - |
| P-Ezrin | Rabbit | 3149 | Cell Signalling technologies | - | 1:100 |
| PGR | Rabbit | ab16661 | Abcam, Cambridge, UK | - | 1:50 |
| Syntaxin-3 | Rabbit | ab133750 | Abcam, Cambridge, UK | 1:100 | - |
| Vimentin | Rabbit | 5741S | Cell Signalling technologies | 1:100 | 1:150 |
| **Secondary antibodies Immunofluorescence** | | | | | |
| **Product** | **Host** | **Cat. #** | **Company** | **IHC-IF** | **ICC-IF** |
| Anti-Rabbit-Alexa Fluor 488 | Donkey | A31573 | Invitrogen | 1:500 | 1:800 |
| Anti-Mouse Alexa Fluor 555 | Donkey | A31570 | Life Technologies | 1:500 | 1:800 |
| Anti-Goat Alexa Fluor 647 | Rabbit | A21446 | Life Technologies | 1:500 | 1:800 |

### Supplementary Materials and Methods

**ECFC angiogenesis assay**

To assess whether MATCH culture medium supplemented with vascular growth factors supported endothelial network formation in a similar manner as conventional endothelial cell culture medium, an in vitro angiogenesis assay was performed. Briefly, 50 µL growth factor reduced Matrigel (Corning) was dispensed into each well of a 96 wells plate and allowed to polymerize for 30 min at 37 ºC. 1.5 x 10^4^ GFP-expressing ECFCs (passage 12) were seeded per well in 100 µL MATCH-medium (ExM) supplemented with 50 ng/mL bFGF (R&D systems) and 20 ng/mL VEGF (Miltenyi Biotec), or in 100 µL endothelial growth medium-2 (EGM2; Lonza) as a control condtion. Cells were incubated at 37 ºC and endothelial network formation was imaged after 5 h and 24 h using a Leica Thunder imaging system (Leica Microsystems, Wetzlar, Germany). Network formation was quantified using AngioTool (v0.6a) (Zudaire *et al.*, 2011), which measures vessel area, length, junction density, and lacunarity.
